# Atazanavir, an FDA-approved antiretroviral, blocks the YKL-40/syndecan-1 axis and extends survival in a glioblastoma model

**DOI:** 10.64898/2026.12.04.771402

**Authors:** Saurabh Upadhyay, Sivakumar Prasanth Kumar, Moustafa T. Gabr

## Abstract

YKL-40 (CHI3L1) is a secreted driver of invasion and myeloid immune suppression in glioblastoma. It has no catalytic site, and every YKL-40-directed agent remains investigational. Screening natural-product and clinical-stage compounds for direct YKL-40 binding, we identified atazanavir, an approved HIV-1 protease inhibitor, as a nanomolar, selective ligand. Atazanavir engaged YKL-40 in cells, disrupted its complexes with syndecan-1 and integrin β5, suppressed FAK and ERK phosphorylation, and was most active in glioma stem-like cells with high baseline YKL-40 secretion. Oral dosing achieved brain tumor exposure and extended median survival in orthotopic GL261 from 27 to 43 days, with reduced CD206⁺ and SPP1⁺ macrophages. In 272 IDH-wildtype astrocytic gliomas, YKL-40 expression independently predicted survival and tracked the myeloid markers atazanavir reduced in mice. Atazanavir is the first FDA-approved drug to engage YKL-40 and extend survival in an immunocompetent glioblastoma model, making the target testable by repositioning rather than de novo development.

## Introduction

Glioblastoma (GBM) progression is sustained by interactions between malignant cells and a microenvironment that supports invasion, vascular growth and immune suppression.^1^ Signals exchanged between malignant cells and surrounding immune and neural cells reinforce mesenchymal-like states and promote glioma growth,^2,3^ and targeting one such circuit, neuronal activity-regulated neuroligin-3, slowed high-grade glioma growth in preclinical models, establishing that secreted mediators of tumor-host communication are tractable drug targets.^4^

YKL-40, also known as chitinase-3-like protein 1 (CHI3L1), is among the most consistently implicated of these mediators.^5^ In GBM cells, YKL-40 promotes syndecan-1-integrin αvβ5 coordination and FAK-ERK signaling, increasing VEGF expression and angiogenic activity.^6^ It also modulates glioma stem-cell states,^7^ and its depletion in glioma cells alters the microenvironment and normalizes tumor neovasculature in human xenografts.^8^ In the immune compartment, the YKL-40-galectin-3 complex promotes monocyte-derived macrophage recruitment and immunosuppressive programs involving NF-κB and C/EBPβ; galectin-3-binding protein competes with galectin-3 for YKL-40, and a galectin-3-binding-protein mimetic peptide that interferes with this complex reduced immune suppression and tumor progression in mouse GBM.^9^ Genetic and chemical-biology evidence converge on the same conclusion: resistance-mutant rescue has recently established that a brain-penetrant small molecule can inhibit YKL-40 on-target and extend survival in GBM models.^10^

YKL-40 is a secreted glycoprotein that has lost catalytic activity; it acts entirely through protein-protein interactions across an elongated, solvent-exposed cleft of nine subsites evolved to bind linear chitin oligomers.^11^ There is no active site to occupy and no obvious pharmacophore to copy. The small molecule inhibitors reported to date cluster into a narrow set of scaffolds, dominated by the 1-(heteroaryl)piperidin-4-amine class recovered by successive virtual-screening campaigns,^12,13^ and we have previously shown that the W99 side chain adopts different conformations depending on the chemical class of the bound ligand,^13^ so that models built on any one complex generalize poorly.

This combination, a strongly validated target with a poorly drugged chemical space, is precisely the situation in which screening decks assembled from natural products and clinical-stage compounds are informative. Natural products and their derivatives remain a dominant source of approved anticancer agents,^14,15^ and their scaffolds span core connectivities, ring topologies and stereochemical configurations that are scarce in conventional synthetic libraries,^16,17^ generating three-dimensional presentations of functional groups suited to extended, shallow grooves.^18,19^ Such collections are also substantially enriched in molecules that have already cleared human pharmacology and safety. Repurposing an approved agent compresses the path from biochemistry to clinical testing, because formulation, dosing and toxicology are established,^20^ which matters disproportionately in a disease where median survival has barely moved in two decades.

Here we screened a library of compounds from such a collection for direct binding to recombinant human YKL-40. The highest-affinity binder was atazanavir, an orally administered HIV-1 protease inhibitor, a molecule whose extended, multi-amide architecture mirrors the oligosaccharide the YKL-40 cleft evolved to accommodate. We then established that atazanavir engages YKL-40 in cells, disrupts its receptor complexes through a genetically defined on-target mechanism, reverses the neurotoxicity of GBM-conditioned medium, reaches intracranial tumor at pharmacologically active exposure, and extends survival in an immunocompetent orthotopic model with the pharmacodynamic signature predicted by its mechanism. Every YKL-40-directed agent reported to date, by us and by others, is investigational: blocking antibodies or novel chemotypes that would each require development from first principles.^7,9,10,12,13^ Atazanavir is, to our knowledge, the first FDA-approved drug shown to engage YKL-40 directly and to extend survival in an immunocompetent GBM model, placing clinical evaluation within reach of repositioning rather than de novo development.

## Results

### A clinical-stage compound collection yields three direct YKL-40 binders

We filtered 2,460 compounds from the MCE Natural Product Library to 212 entries by excluding catechols, phenols, hydroquinones, metals and Michael acceptors, removing frequent-hitter and reactive chemotypes before any binding measurement (screen quality control in Fig. S1). The screened population was unimodal (Fig. S1A,B), and was notably enriched in clinically advanced matter: 47 of 212 entries (22%) carried a reported development status, of which 37 are approved drugs (top 10 entries are presented in Table S1). Compounds were screened at 100 µM against 20 nM labelled recombinant human YKL-40 by temperature-related intensity change (Fig. 1A). Across the 212 entries, normalized fluorescence was centered at 0.7644 with a standard deviation of 0.0138. Four compounds (1.9%) fell outside the compound-population mean ± 2.5 s.d. (Fig. 1A): atazanavir (+3.79 s.d.), aurantiamide (+2.68 s.d.), N-methylflindersine (-8.39 s.d.) and nerolidol (-2.86 s.d.). Nerolidol was not pursued, being supplied as an isomer mixture whose volatility precludes reliable concentration control in extended titrations.

All advanced compounds (Fig. 1B) were re-tested in concentration-response format for YKL-40 binding (Fig. 1C). Atazanavir bound with K_D_ 53 nM (95% CI 34-82 nM), aurantiamide 1.05 µM (0.66-1.61 µM) and N-methylflindersine 47.5 µM (32.4-70.0 µM), a 20-fold and approximately 890-fold span. The thermophoretic amplitude for N-methylflindersine was small (ΔF_norm_ 0.014 versus 0.089 for atazanavir), and its affinity should be regarded as an upper-bound estimate.

Atazanavir binding was confirmed orthogonally by surface plasmon resonance (SPR) across four independent protein preparations, giving a steady-state K_D_ of 89 nM (95% CI 73-109 nM) (Fig. 1D). The 1.7-fold difference from the solution measurement is within the range expected between immobilized and solution-phase formats. Against a counter-screen of eight related or pathway-adjacent proteins at 10 µM, CHI3L2, CHIT1, galectin-3 (LGALS3), galectin-3-binding protein (LGALS3BP), syndecan-1, integrin β5, CD44 and RAGE, responses were 2.2-5.9 RU against 84.3 ± 4.7 RU for YKL-40, corresponding to a selectivity window of at least 14-fold and in most cases greater than 20-fold (Fig. 1E). Notably, atazanavir does not bind the YKL-40 partners themselves, indicating that any complex disruption must act through the chitinase-like protein.

**Figure 1.**
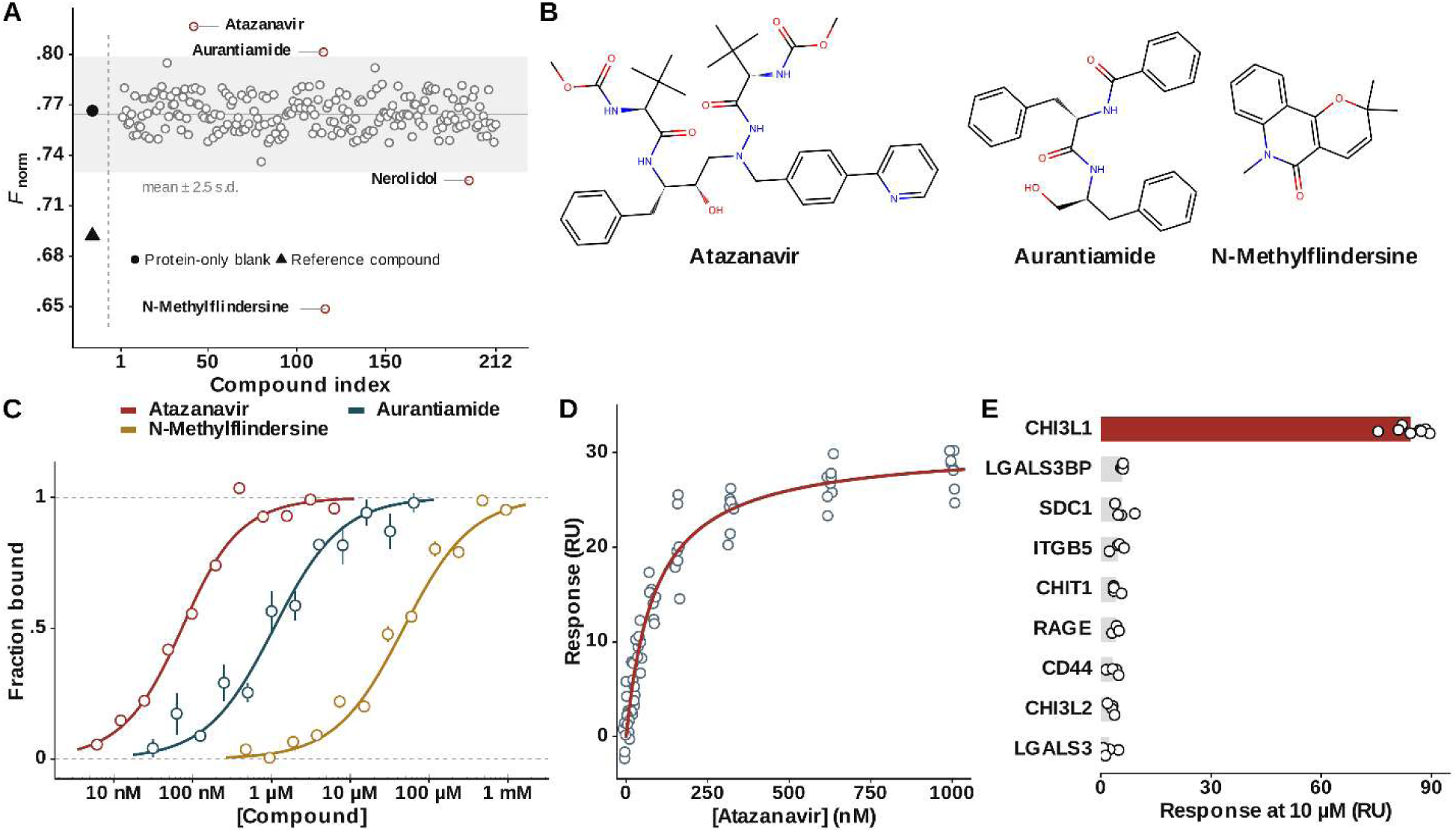
A clinical-stage natural-product collection yields selective YKL-40 binders. **A**, Single-point screen of 212 entries at 100 µM against 20 nM YKL-40, ranked by normalized fluorescence. Solid line, compound-population mean; shaded band, mean ± 2.5 s.d.; red, the four compounds outside the window. Open symbols, protein-only (circle) and reference (triangle) controls. **B**, Structures of the three binders advanced to dose-response, with fitted K_D_. **C**, Microscale thermophoresis against YKL-40, expressed as fraction bound; points are means of three independent measurements, error bars s.e.m., curves are 1:1 binding fits incorporating target depletion. **D**, SPR steady-state analysis across four protein preparations for atazanavir/YKL-40 interaction; curve is a global 1:1 Langmuir fit. **E**, Counter-screen at 10 µM against eight related proteins; bars are means of four preparations, points individual preparations.

### Receptor-derived pharmacophore models define the features a YKL-40 ligand must present

Atazanavir bears no chemical resemblance to any co-crystallized YKL-40 inhibitor (Morgan-fingerprint^21^ Tanimoto *T*_c_ = 0.11-0.27 across the six, Fig. S2), so its binding mode could not be inferred from an existing template. We therefore built pharmacophore hypotheses from the protein coordinates alone. Pocket descriptors computed across six YKL-40-inhibitor co-crystal structures and the carbohydrate complex^22,23^ describe a long, exposed groove, volume approximately 1,000-1,100 Å^3^, surface 1,100-1,300 Å^2^, and ellipsoid axis ratios b/a of 0.14-0.25 and c/a of 0.04-0.10, with depth varying considerably between complexes, and with the carbohydrate-bound structure adopting a wider, deeper geometry than any inhibitor complex (Fig. S2A,B). Interaction fingerprints across the seven complexes^24^ identify the aromatic residues W99, W352, Y27, F261 and F58 as the dominant contributors to pocket hydrophobicity, with the W352 π-stack the most persistent contact and the deepest from bulk solvent; D207 salt bridges appear only in the 4-aminopiperidine subset (8R4X, 8R41, 8R42) (Fig. S3C). Quadrant analysis of chemical against interaction similarity placed most complexes in the different-chemistry, different-interaction quadrant, with that same subset reaching pairwise interaction similarities of 0.56-0.68 (Fig. S3A,B). YKL-40 therefore relies on spatially conserved interaction hotspots rather than a fixed set of scaffolds, and no single structure serves as a general template. Receptor-derived models were generated with a diffusion model operating on the graph representation of pocket atoms,^25^ using the structures whose bound inhibitors were most (10KA) and least (10JV) similar to atazanavir. Both yielded eight features, three hydrogen-bond acceptors, one donor, two aromatic and two hydrophobic, and hierarchical agglomerative clustering of the two produced a five-feature consensus hypothesis (Fig. S4). Proximity analysis assigned these features to specific residues: T293, Y206 and R263 form the hydrogen-bonding core, W352 provides an invariant π-stacking anchor, and M204 contributes the foundational hydrophobic contact (Fig. S4).

Systematic pruning established which features carry the discriminating power. The 8R41 and 8R42 inhibitors were excluded from the active set because their D207 salt bridge is represented by positive-ionisable rather than acceptor chemistry and is therefore inconsistent with the consensus HBA3 feature, leaving four actives; these gave 67 conformers against 14,049 conformers from 918 property-matched decoys, an evaluation set of 14,116 conformers at a molecule-level active-to-decoy ratio of 1:229.5. Five-feature models derived from either individual structure recovered no actives, and four-feature models retaining HBD1 likewise recovered none (Fig. S5A,B). Removing the features that individual-model analysis had flagged as unfavorable, HBD1 in both models, AROM2 and HYD1 in 10KA, AROM2 and HBD2 in 10JV, and re-clustering gave an optimized five-feature consensus model that recovered three of four actives with an ROC-AUC of 0.818 (Fig. S5C,E). The overlapping AROM1 and HYD2 features occupy juxtaposed positions between W352 and M204; deleting AROM1 reduced the ROC-AUC to 0.798, whereas deleting HYD2 raised it to 0.936 (Fig. S5E). Atazanavir fitted this four-feature consensus model (HBA1, HBA2, HBA3, AROM1) with a pharmacophore-feature RMSD of 0.68 Å: HBA1 and HBA3 matched the hydroxyl and hydrazine moieties of its aza-hydroxyethylamine core, and HBA2 and AROM1 the pyridyl nitrogen and the pyridyl-phenyl group (Fig. S6A). Scanning receptor and ligand shape tolerances in 0.5 Å increments, the combination of 2.5 Å and 0.5 Å gave an ROC-AUC of 0.950 with complete actives recovery and an EF_5%_ of 9.81 (Fig. S6D); tighter combinations reached EF_5%_ 14.71 but recovered fewer actives, and we prioritized recovery because the model was intended for pose generation rather than database screening. Fitted poses obtained with and without shape constraints arranged their functional groups similarly (Fig. S6A-C); energy minimization of the shape-constrained pose displaced it by 3.45 Å (mRMSD; Fig. S6B,C). Validation against four known inhibitors showed that the four-feature model aligned CHI3L1-IN-1 (feature RMSD 0.784 Å; the 8R4X co-crystal inhibitor, included as an internal consistency check) and G28 (0.330 Å) but not K284 or G721-0282 (Fig. S7); relaxing AROM1 to give a three-HBA variant aligned all four, spanning the 4-aminopiperidine, oligopyridine, thio-substituted quinazoline and pyridopyrimidine classes (Fig. S8). This ensemble approach^26^ was necessary because models built from any single complex performed poorly, consistent with our earlier finding that a ten-feature model derived from the 8R4X complex recovered no actives even at a four-of-ten feature match.^12^

### Docking places atazanavir in the central subsites with a peptidomimetic-like pose

We next sought energetically favorable poses by docking atazanavir into the 10KA receptor.^27^ Multiple runs with different random seeds were clustered at a 2.5 Å RMSD threshold, and the top five clusters gave distinct binding modes (Fig. S9A,B). The representative pose of cluster #18, with a Vina score of -10.6 kcal mol, was selected as the best pose (Fig. S9C). It occupies the central region of the cleft across the -2, -1 and +1 subsites, in contrast to the carbohydrate-bound reference structure, which spans subsites -3 to +3 (Fig. S10).

The docked pose forms hydrogen bonds between R263 and the aza-hydroxyethylamine core, R35 and E290 and one tert-leucine moiety, and W99 and Y141 and a terminal carbamate (Fig. S9E). A network of aromatic residues π-stacks with the heterocycles: Y27, W352 and Y206 with the pyridyl-phenyl group, and W99 with the phenyl group. These contacts reproduce the interactions predicted by the consensus model for Y206 (HBA2), R263 (HBA3) and W352 (AROM1), although T293 (HBA1) did not hydrogen-bond in this pose. The pharmacophore-aligned and docked poses agree to 2.5 Å (Fig. S9C, inset). Encoding the docked-pose interactions as a structural interaction fingerprint placed the atazanavir-10KA pair in the top-left quadrant of the similarity analysis, interaction similarity 0.61 against chemical similarity 0.27 (Fig. S3), that is, different chemistry, similar contacts. Direct superposition confirms this: the pyridyl-phenyl group shared by atazanavir and the 10KA bicyclic cyclopentapyrrole inhibitor sits deep in the cleft, and the two scaffolds adopt similar overall orientations (Fig. S9D). A synthetic peptidomimetic therefore recapitulates the binding mode of a co-crystallized inhibitor it does not resemble.

### The predicted binding mode is stable over molecular dynamics simulation

To test whether this pose persists under dynamics, we simulated the YKL-40-atazanavir complex for 300 ns in explicit solvent using the AMBER ff14SB and GAFF2 force fields.^28^ The protein backbone fluctuated around 1.0-1.3 Å RMSD and the ligand around 1.59 Å after 180 ns, with excursions to 2.43 Å (Fig. 2A). Interaction fingerprints calculated over the stable 180-300 ns window^24^ identified a persistent hydrogen-bond network involving W31, R35, W99, Y206, R263 and W352, with W99, Y206 and W352 engaging the heterocycles through π-stacking at occupancies above 90%, alongside hydrophobic contacts from Y27, W31, W99, M204, Y206, F261 and W352 (Fig. 2B-D). D207 formed a salt bridge with the protonated amine of the terminal carbamate, an interaction captured in the simulation despite the absence of a corresponding ionic feature in the consensus model, and an obvious addition for any optimization campaign. The simulated pose continued to satisfy the consensus features (Fig. 2D), and the functional roles of the binding-site residues are summarized in Fig. S11.

**Figure 2.**
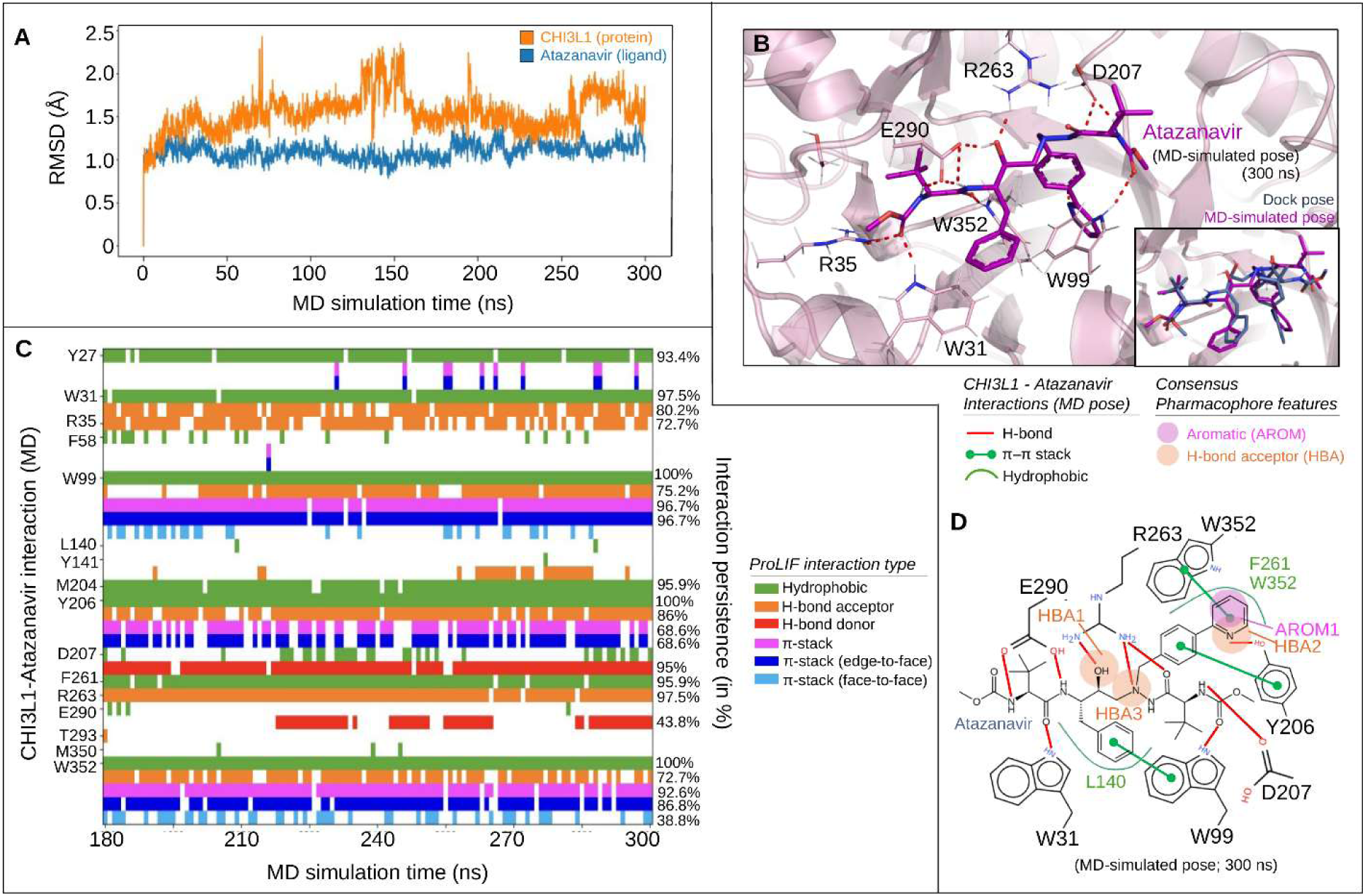
Structural stability and interaction persistence of the YKL-40-atazanavir complex over 300 ns. **A**, RMSD of the YKL-40 backbone and of atazanavir across the simulation. **B**, Simulated pose at 300 ns (purple) hydrogen-bonding (red dashes) with binding-site residues. Inset, comparison of docked (blue) and simulated (purple) poses. **C**, Interaction-persistence barcode over the stable 180-300 ns window; interactions with occupancy above 30% are shown, identified from ProLIF fingerprints, with occupancies given at right. **D**, Two-dimensional interaction map of the simulated pose at 300 ns.

The feature compliance of the consensus model, the agreement between docked and simulated poses, and the interaction similarity to the 10KA peptidomimetic support a consistent binding-mode hypothesis for atazanavir within the YKL-40 cleft. We emphasize that this is a model: it is not a co-crystal structure, and the experiments that follow test its functional consequences rather than its atomic accuracy.

### Atazanavir engages YKL-40 inside cells and disrupts its receptor complexes

To test engagement in a cellular context, we used the cellular thermal shift assay in three YKL-40-expressing models: U87MG-CHI3L1, the patient-derived line GBM-PD02, and GL261-CHI3L1. Atazanavir at 3 µM shifted the YKL-40 melting temperature by +4.05 °C, +3.14 °C and +4.03 °C respectively, whereas a structurally matched inactive analogue (atazanavir S,S,R,S-diastereomer) produced shifts of +0.39 to +0.56 °C that did not differ from vehicle (Fig. 3A,B; all replicates in Fig. S12A). Thermal stabilization at 55 °C was concentration-dependent with closely concordant EC_50_ values of 0.63, 0.62 and 0.60 µM across the three models, and was absent for the inactive analogue at every concentration tested (Fig. 3C, Fig. S12B, Table S2).

**Figure 3.**
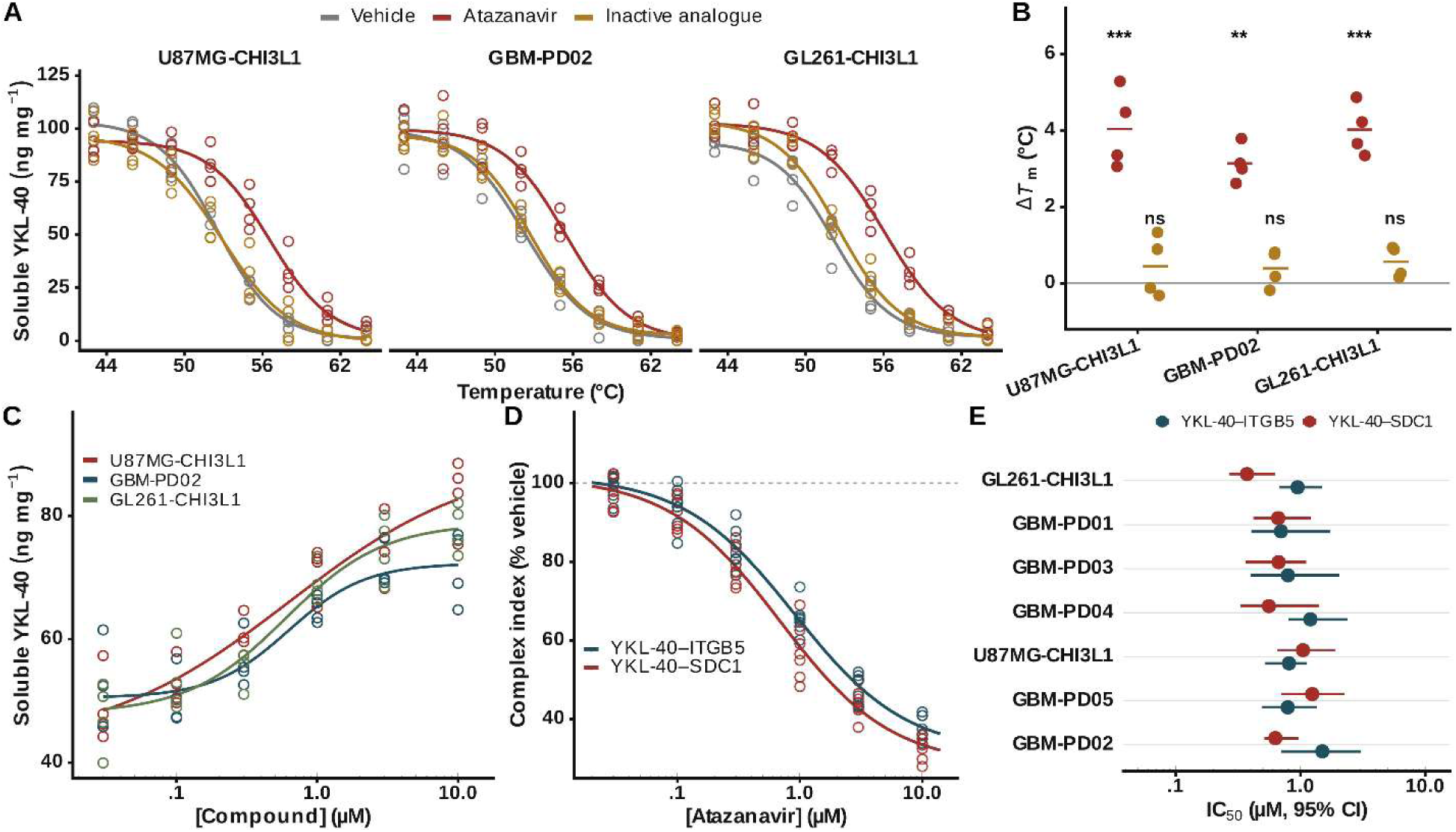
Atazanavir engages YKL-40 in cells and disrupts its receptor complexes. **A**, Cellular thermal shift in three models; points are means of four biological replicates, error bars s.d., curves Boltzmann fits. **B**, Melting-temperature shift relative to vehicle; points are individual biological replicates, bars means. **C**, Thermal stabilization at 55 °C; filled symbols atazanavir, open symbols inactive analogue. **D**, YKL-40-SDC1 and YKL-40-ITGB5 complex index pooled across seven models; points are model means, error bars s.d. **E**, Per-model IC_50_ with 95% confidence intervals.

We then asked whether engagement translates into disruption of the interactions through which YKL-40 signals. Using homogeneous time-resolved fluorescence (HTRF) to measure YKL-40-syndecan-1 and YKL-40-integrin β5 complexes, atazanavir produced concentration-dependent suppression of both in all seven models tested, with geometric mean IC_50_ values of 0.69 µM (range 0.37-1.24) and 0.93 µM (range 0.70-1.50) respectively; the two complexes did not differ in potency (paired *P* = 0.21) (Fig. 3D,E; per-model curves in Fig. S13, fitted parameters in Table S2). Suppression was substantial but incomplete, plateauing at 15-39% of vehicle depending on model and complex (mean maximal disruption 71% and 68%; paired *P* = 0.22), consistent with competition against a multivalent, high-avidity interaction rather than stoichiometric blockade. That atazanavir disrupts both complexes to the same extent indicates that it acts on YKL-40 itself rather than on either partner interface, consistent with the absence of binding to syndecan-1 or integrin β5 in the counter-screen (Fig. 1E).

### Genetic epistasis establishes that the cellular effect requires YKL-40

We therefore asked if atazanavir would still work when its target is removed. In GBM-PD02 cells, atazanavir at 3 µM reduced the YKL-40-syndecan-1 complex index from 99.3 ± 7.5 to 54.5 ± 3.6% of control (Δ -44.8 points, *P* = 2.6 × 10^-5^). In YKL-40-knockout cells the basal complex signal fell to 54.4 ± 5.1%, the same floor reached by drug treatment, and atazanavir produced no further change (Δ -2.7 points, *P* = 0.34). The genotype × treatment interaction was highly significant (*P* = 7.7 × 10^-8^). Re-expression of wild-type YKL-40 in the knockout background restored both the basal signal (95.1 ± 7.2%) and the full drug response (Δ -40.6 points, *P* = 3.8 × 10^-5^) (Fig. 4A).

**Figure 4.**
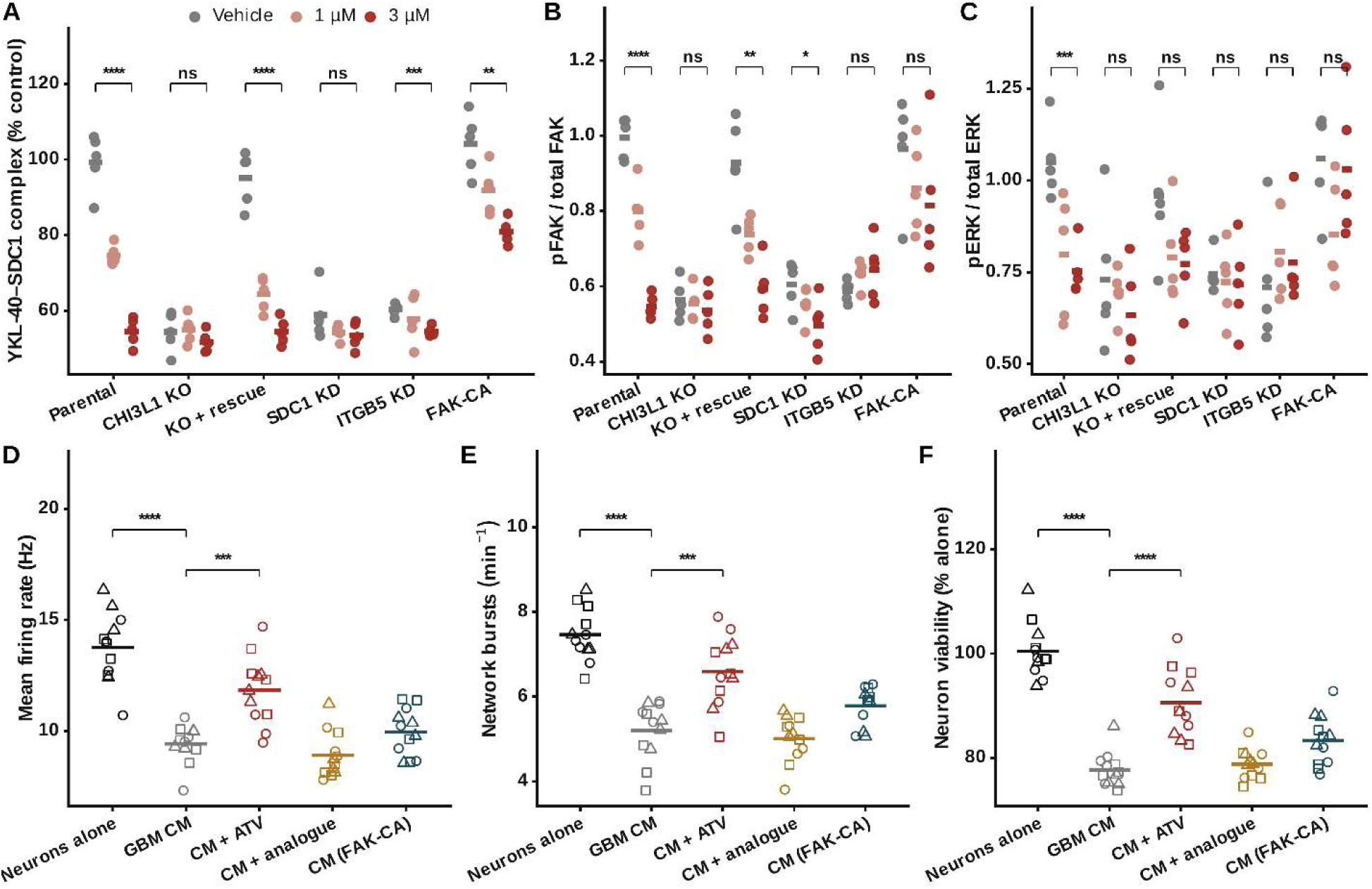
Genetic epistasis places atazanavir in the YKL-40-SDC1/ITGB5-FAK axis. **A-C**, GBM-PD02 derivatives treated with vehicle, 1 or 3 µM atazanavir; points are individual biological replicates (n = 5), bars means. Brackets compare vehicle with 3 µM within each genotype. **D-F**, Human iPSC-derived neurons exposed to GBM-conditioned medium; points are differentiation batches, symbol shape denotes donor (n = 3 donors × 4 batches).

Knockdown of either partner, syndecan-1 or integrin β5, lowered the basal signal and largely occluded the drug effect (Δ -5.4 and -5.9 points), placing atazanavir’s action within the same axis rather than in a parallel pathway. Expression of constitutively active FAK, which bypasses receptor-proximal signaling, preserved a high basal signal but halved the drug response (Δ -23.3 points), positioning FAK downstream of the drug-sensitive step. Consistent with this topology, atazanavir reduced FAK phosphorylation by 45.1% in parental cells (*P* < 10^-4^) with no effect in YKL-40-knockout cells (-4.7%, *P* = 0.48), and reduced ERK phosphorylation by 28.3% (*P* = 0.001), again lost on knockout (Fig. 4B,C). VEGF secretion was not significantly altered in this short-exposure format (-7.8%, *P* = 0.35).

### Atazanavir protects neurons from GBM-conditioned medium

Because YKL-40 acts on the neural as well as the immune compartment, we tested whether blocking it protects neurons from tumor-derived signals. Conditioned medium from GBM cells suppressed the mean firing rate of human iPSC-derived neurons from 13.77 ± 1.55 to 9.43 ± 0.85 Hz, network bursting from 7.46 ± 0.62 to 5.21 ± 0.68 min^-1^, and viability to 77.7 ± 3.3% of neurons cultured alone (all *P* < 10^-4^; three donors × four differentiation batches). Treating the tumor cells with atazanavir before medium transfer restored firing to 11.86 ± 1.52 Hz (+25.8%, *P* = 1 × 10^-4^), bursting to 6.59 ± 0.83 min^-1^ (+26.6%, *P* = 2 × 10^-4^) and viability to 90.6 ± 6.3% (+16.6%, *P* < 10^-4^). The inactive analogue produced no rescue on any measure, and the FAK-bypass line was only marginally rescued, matching the epistasis result (Fig. 4D-F).

### Migration is inhibited below cytotoxic concentrations, and response tracks baseline YKL-40 in patient-derived cells

Across five patient-derived lines and GL261, atazanavir inhibited transwell migration with IC_50_ values of 1.09-1.95 µM, consistently below the concentrations affecting ATP viability (4.0-6.2 µM in five of six models, and above 30 µM in GBM-PD01), a 2- to 5-fold separation in those five models and greater than 28-fold in GBM-PD01 (Fig. 5A-C; per-model curves with inactive-analogue controls in Fig. S14, parameters in Table S2). In normal human astrocytes, viability was essentially unaffected up to 30 µM, giving a clear cytotoxicity window. Migration in astrocytes, however, was inhibited with an IC_50_ of 1.20 µM, indistinguishable from the tumor lines, expected if astrocyte motility is itself YKL-40-dependent, and a result we report without claiming tumor selectivity for this phenotype.

**Figure 5.**
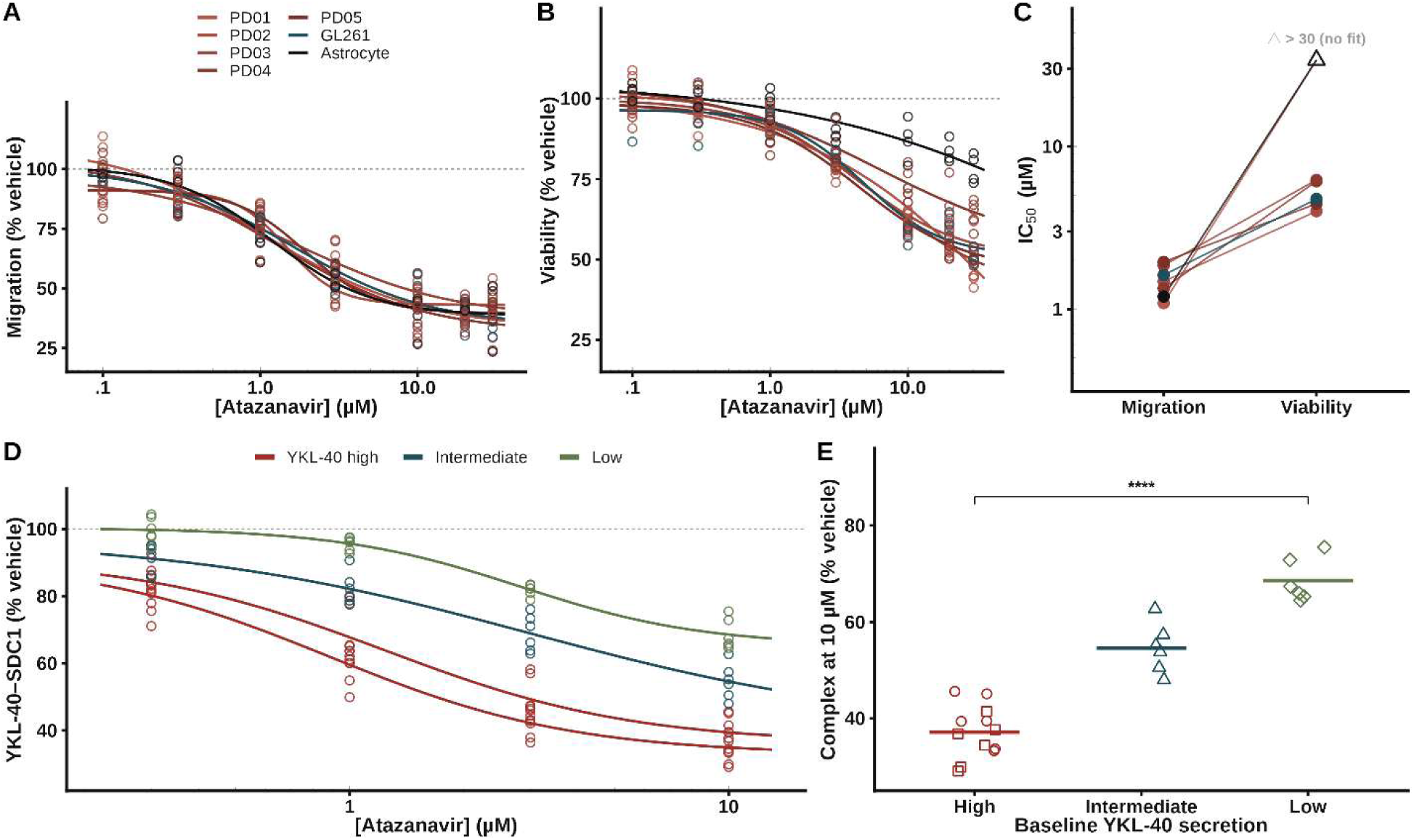
Migration inhibition precedes cytotoxicity, and response tracks baseline YKL-40. **A**,**B**, Transwell migration and ATP viability across seven models; points are means of four biological replicates, error bars s.d. **C**, Paired IC_50_ comparison; triangles denote values above the tested range. **D**, YKL-40-SDC1 complex in four patient-derived glioma stem-like lines colored by YKL-40 stratum. **E**, Complex index at 10 µM by stratum; symbol shape denotes cell line.

In four patient-derived glioma stem-like cell lines stratified by baseline YKL-40 secretion, complex suppression at 10 µM was 37.2 ± 5.4% of vehicle in the two YKL-40-high lines, 54.6 ± 5.2% in the intermediate line and 68.6 ± 4.5% in the YKL-40-low line, with viability preserved above 80% throughout (Fig. 5D,E). With a single line in each of the intermediate and low strata, this gradient is exploratory and we report it without a statistical comparison.

### Atazanavir reaches intracranial tumor at oral doses

Atazanavir showed an MDCK-MDR1 efflux ratio of 2.95, confirming it as a P-glycoprotein substrate. Unbound fractions were 0.114 ± 0.019 in plasma and 0.079 ± 0.012 in brain (Fig. 6D,E, Table S3). After a single 20 mg kg^-1^ oral dose in orthotopic tumor-bearing mice, plasma concentrations peaked at 4,988 ng mL^-1^ at 1 h and intracranial tumor at 2,095 ng g^-1^ at 2 h (Fig. 6A). Area-under-curve ratios gave a K_p_ of 0.21 for normal brain and 0.35 for tumor; correcting for differential protein binding, K_p,uu_ was 0.15 and 0.25 respectively (Fig. 6C, Table S3). Tumor exposure consistently exceeded normal brain, consistent with regional blood-brain barrier disruption. Expressed as estimated unbound concentration, tumor exposure approached but did not exceed the range over which engagement was measured in cells (Fig. 6B).

**Figure 6.**
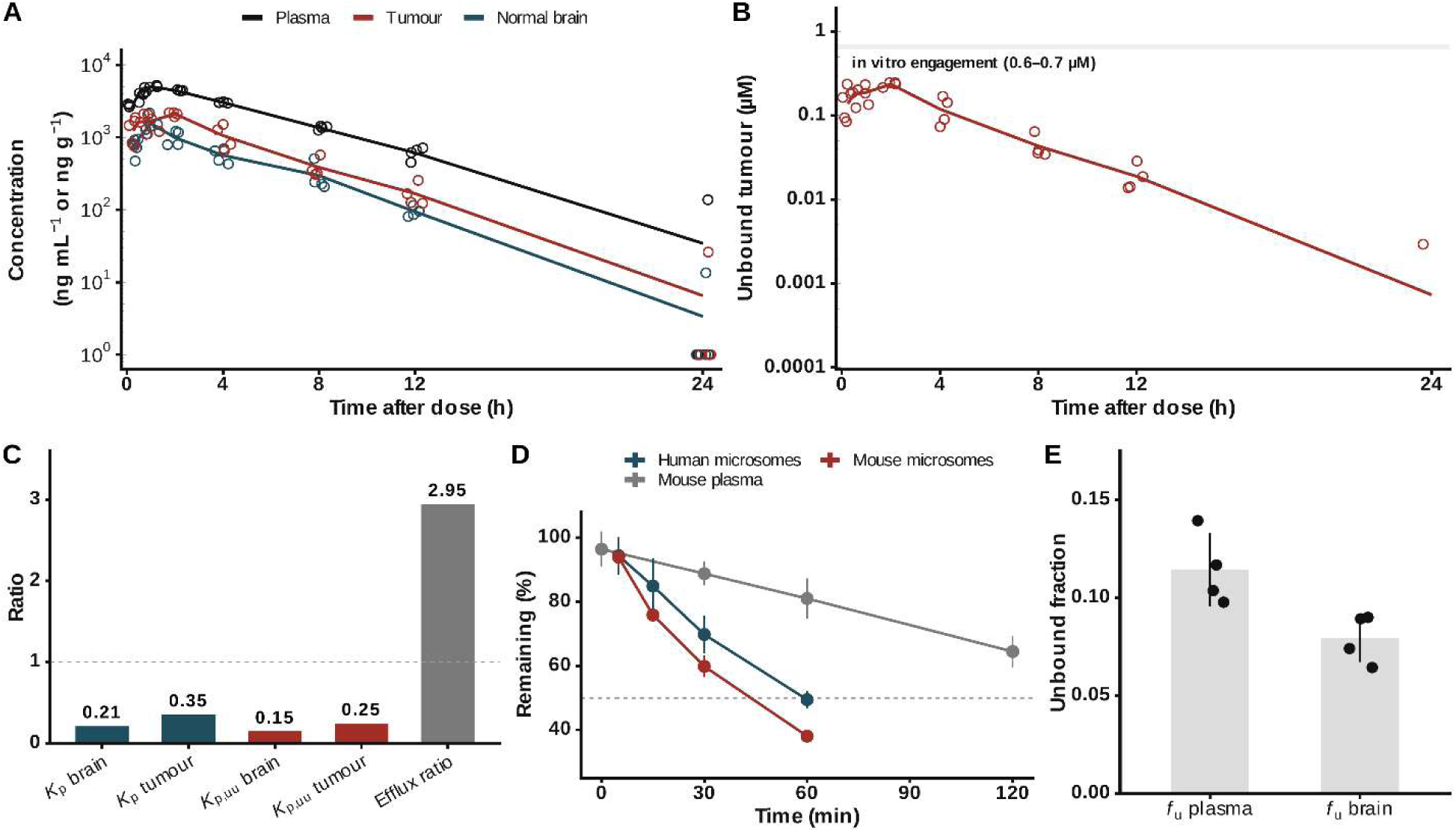
Atazanavir reaches intracranial tumor after oral dosing. **A**, Concentrations after a single 20 mg kg^-1^ oral dose; points are means of four mice, error bars s.d. **B**, Estimated unbound tumor concentration against the in vitro engagement range (shaded). **C**, Distribution ratios and MDCK-MDR1 efflux ratio. **D**, Metabolic and plasma stability. **E**, Unbound fractions; bars means, points individual replicates.

### Oral atazanavir engages YKL-40 in tumor, remodels the myeloid compartment and extends survival

In immunocompetent mice bearing orthotopic GL261 tumors, randomized in three blocks with blinded endpoint assessment (n = 15 per group), once-daily oral atazanavir from day 5 to 25 extended median survival from 27 days (vehicle) to 37 days at 20 mg kg^-1^ and 43 days at 40 mg kg^-1^ (log-rank P = 0.038 and 1.8 × 10^-4^; overall P = 2.5 × 10^-6^). Block-stratified Cox models gave hazard ratios of 0.42 (95% CI 0.19-0.91) and 0.21 (0.09-0.52), with a significant dose trend (HR 0.63 per 10 mg kg^-1^, *P* = 5.1 × 10^-5^) (Fig. 7A,B, Table S4). The 10 mg kg^-1^ arm conferred no benefit (HR 1.75).

**Figure 7.**
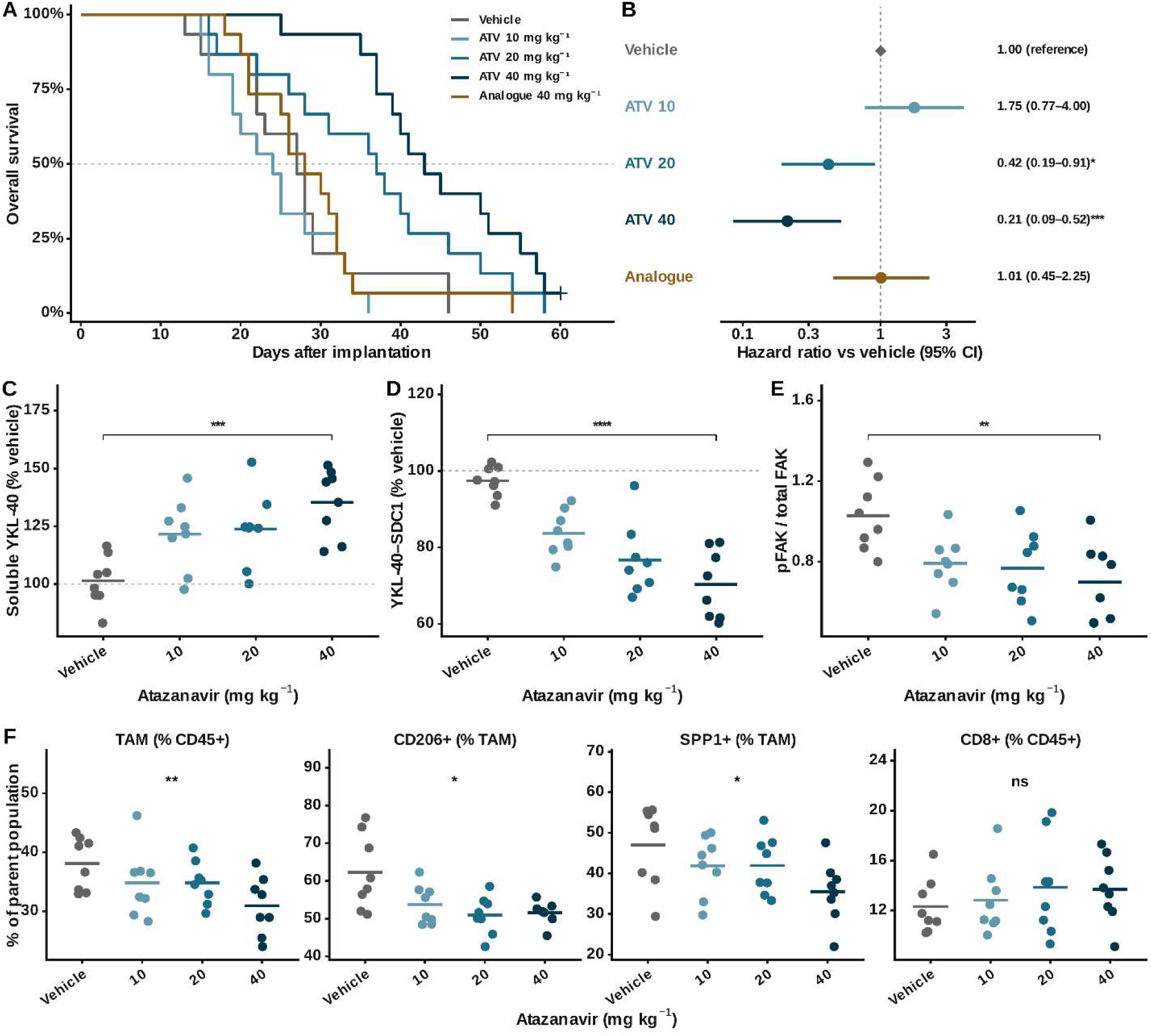
Oral atazanavir engages YKL-40 in tumor and extends survival. **A**, Kaplan-Meier survival in orthotopic GL261 (*n* = 15 per group). **B**, Block-stratified Cox hazard ratios versus vehicle. **C-E**, Terminal pharmacodynamics 4 h after the final dose (*n* = 8 per group); brackets compare vehicle with 40 mg kg^-1^. **F**, Tumor immune compartment by flow cytometry.

Terminal pharmacodynamics at 4 h after the final dose demonstrated dose-dependent target engagement in tumor tissue: soluble YKL-40 by in-tumor CETSA rose 19.9%, 22.1% and 33.5% above vehicle across the three dose levels (trend ρ = +0.64, *P* = 10^-4^); the YKL-40-syndecan-1 complex index fell 14.1%, 21.2% and 27.9% (ρ = -0.80, *P* < 10^-4^); and pFAK fell 23.0%, 25.3% and 32.0% (ρ = -0.54, *P* = 0.0014) (Fig. 7C-E, Table S5).

Tumor drug concentration correlated inversely with complex index across individual animals (Spearman ρ = -0.53, *P* = 0.007; Fig. S15D). pERK was not significantly altered in vivo, and VEGF fell only at the top dose (-20.6%, *P* = 0.035).

The myeloid compartment responded in the direction predicted by YKL-40 biology: total tumor-associated macrophages fell 18.8% at 40 mg kg^-1^ (*P* = 0.009), CD206^+^ macrophages fell 17-18% at 20 and 40 mg kg^-1^ (*P* = 0.015 and 0.018), and SPP1^+^ macrophages, a suppressive subset associated with impaired T-cell function and poor prognosis in glioma,^29^ fell 24.5% at 40 mg kg^-1^ (*P* = 0.020), each with a significant dose trend (Fig. 7F). CD8^+^ T-cell frequency was unchanged. Intratumoral IL-10 decreased 19.2% at the top dose (*P* = 0.016, trend *P* = 0.014) with a reciprocal IL-12p70 trend (*P* = 0.009); TNF, CXCL10 and TGF-β were unchanged (Fig. S15A, Table S5). Dosing was well tolerated in tumor-free mice over 21 days. Weight nadirs were indistinguishable from vehicle at 10 and 20 mg kg^-1^; at 40 mg kg^-1^ the nadir was 94.7 ± 1.7% of baseline (*P* = 0.008), with maximum clinical scores of 1 in all animals (Fig. S15B,C).

### YKL-40 marks a suppressive myeloid state and independently predicts survival in human glioma

To establish whether the YKL-40-driven myeloid phenotype reversed by atazanavir in GL261 tumors is represented in human disease, we analyzed 272 IDH-wildtype astrocytic gliomas from the Chinese Glioma Genome Atlas,^30^ among whom 213 died. CHI3L1 expression stratified overall survival, with a median of 27.4 months in the lowest tertile against 14.2 months in the highest (log-rank *P* = 1.7 × 10^-6^; Fig. 8A). Because YKL-40 rises steeply with tumor grade, we fitted a multivariable Cox model adjusting for age, sex, grade, transcriptional subtype, radiotherapy and chemotherapy; CHI3L1 remained independently prognostic (HR 1.23 per SD, 95% CI 1.04-1.45, *P* = 0.016; Fig. 8B) and improved on the clinical model alone (likelihood-ratio χ^2^ = 5.82, *P* = 0.016; C-index 0.671 to 0.679), with the proportional-hazards assumption satisfied (*P* = 0.38).

**Figure 8.**
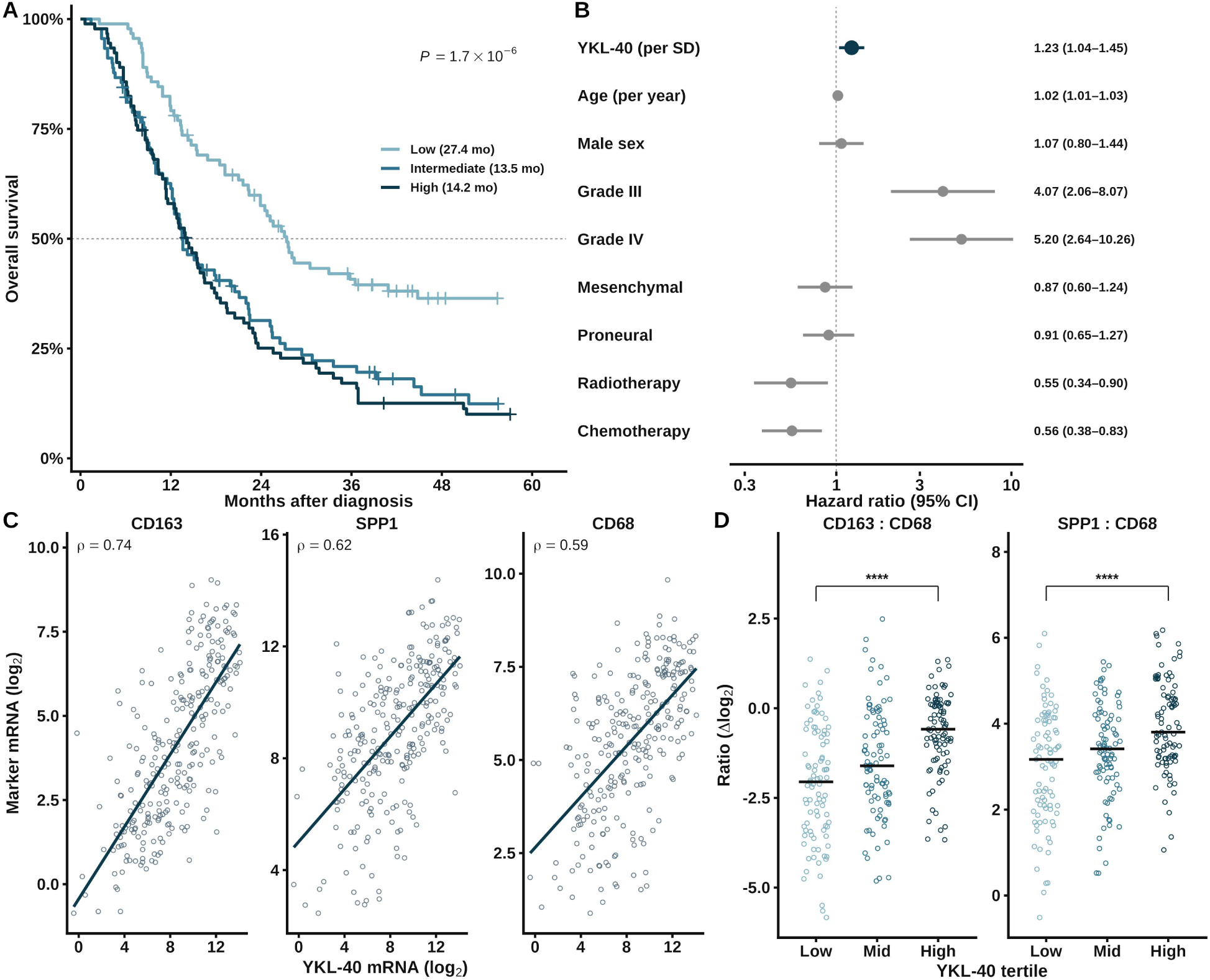
YKL-40 expression marks a suppressive myeloid state and independently predicts survival in human IDH-wildtype astrocytic glioma. A, Kaplan-Meier overall survival by CHI3L1 tertile in 272 CGGA patients; median survival is given in the key. B, Multivariable Cox model adjusted for age, sex, WHO grade, transcriptional subtype, radiotherapy and chemotherapy; points are hazard ratios, bars 95% confidence intervals, YKL-40 highlighted. C, Spearman correlations between CHI3L1 and myeloid markers across the same cohort; points are individual patients, lines linear fits. D, CD163 and SPP1 expressed relative to CD68 as log_2_ differences across CHI3L1 tertiles; points are individual patients, bars medians, brackets compare the lowest with the highest tertile (\*\*\*\**P* < 10^−4^, Mann-Whitney).

CHI3L1 expression correlated with markers of the immunosuppressive myeloid compartment: CD163 (ρ = 0.74, *P* = 2 × 10^-48^), SPP1 (ρ = 0.62, *P* = 3 × 10^-30^) and CD68 (ρ = 0.59, *P* = 6 × 10^−27^), and all three associations were retained after adjustment for grade, age and mesenchymal subtype (partial ρ = 0.66, 0.54 and 0.54; Fig. 8C). To separate a shift in macrophage phenotype from an increase in macrophage content, we normalized each suppressive marker to CD68. Both ratios rose across CHI3L1 tertiles (CD163:CD68 and SPP1:CD68, *P* < 10^-5^ for the lowest versus the highest tertile; Fig. 8D), indicating that YKL-40-high human tumors carry a myeloid compartment that is qualitatively more suppressive rather than simply more abundant. These data place the CD206^+^/SPP1^+^ macrophage state reduced by atazanavir in immunocompetent mice within the patient population that a YKL-40-directed trial would enroll.

## Discussion

This study identifies atazanavir as a direct ligand of YKL-40 and links its engagement to disruption of YKL-40-syndecan-1 and YKL-40-integrin β5 complexes, reduced FAK signaling, changes in the tumor myeloid compartment, and prolonged survival in an orthotopic GBM model. The convergence of biophysical, cellular, genetic and in vivo evidence supports a model in which atazanavir acts through YKL-40 to alter receptor-proximal signaling.

The genetic experiments provide the clearest evidence that the cellular effects depend on YKL-40. YKL-40 deletion eliminated atazanavir-mediated complex disruption, and wild-type re-expression restored the response. The inactive diastereomer showed no detectable activity in vitro and did not improve survival in vivo. Together, these results support action through the YKL-40-syndecan-1/integrin β5-FAK axis. They do not, however, exclude a contribution from atazanavir’s established HIV-1 protease activity, which remains intact in the compound.

The effects extended beyond tumor-cell signaling. Conditioned medium from atazanavir-treated GBM cells was less disruptive to neuronal firing and viability, while treatment reduced migration at concentrations below those that affected tumor-cell viability. In vivo, treatment was accompanied by fewer CD206-positive and SPP1-positive tumor-associated macrophages and lower intratumoral IL-10. These findings are consistent with effects on neural and myeloid components of the tumor microenvironment, although the unchanged CD8-positive T-cell frequency and limited cytokine changes argue against a broad immune response. VEGF was not altered in vitro and decreased only at the highest in vivo dose. Migration was inhibited to a similar extent in normal astrocytes and tumor cells, so this phenotype should not be interpreted as tumor-selective.

A key translational question is whether atazanavir reaches tumor concentrations sufficient for YKL-40 engagement. After a single oral dose, estimated unbound tumor C_max_ was approximately threefold below the in vitro CETSA EC_50_ and HTRF IC_50_ values. In a separate repeat-dose cohort, tumor CETSA stabilization and suppression of the YKL-40-syndecan-1 complex increased with dose; tumor drug concentration also correlated inversely with the complex index. The apparent difference between single-dose exposure and repeat-dose pharmacodynamics remains unresolved. It may reflect differences between whole-tumor measurements and the extracellular compartment where YKL-40 acts, or accumulation during repeated dosing. Studies measuring unbound tumor exposure and target engagement together across dose and time will be needed to clarify this relationship.

Comparisons with human CNS exposure remain uncertain. The mouse tumor K_p,uu_ was 0.25, and drug exposure was higher in tumor than in contralateral brain, indicating preferential distribution to tumor tissue in this model. Clinical studies of atazanavir report total CSF concentrations below 1% of plasma concentrations.^31^ A separate study reported a geometric mean unbound CSF-to-plasma ratio of 0.09.^32^ These measures describe different compartments: CSF does not necessarily reflect brain interstitial exposure, and the tumor measurements here were obtained in a setting with a disrupted blood-brain barrier. Atazanavir is a P-glycoprotein substrate, and species differences in transporter activity may further complicate translation.^33–34^ A preoperative pharmacokinetic and pharmacodynamic study could determine whether human tumors achieve measurable atazanavir exposure and YKL-40-syndecan-1 complex suppression. Atazanavir’s human dosing and safety experience may support such an evaluation, but does not establish that an effective GBM exposure is achievable. A head-to-head comparison in YKL-40-wild-type versus knockout tumors, in which an on-target agent should lose efficacy entirely, is the principal follow-up required.

Atazanavir extended median survival from 27 days to 37 or 43 days at 20 or 40 mg kg^-1^, respectively, whereas the 10 mg kg^-1^ dose did not improve survival. The nominally unfavorable hazard ratio in that arm (1.75, 95% CI 0.77-4.00) is not statistically distinguishable from vehicle, and we interpret it as absence of effect at subtherapeutic exposure rather than as harm. This is a substantial effect in the GL261 model. Further work should test efficacy across additional models and determine whether tumor YKL-40 predicts response in a larger, clinically relevant sample. The human data place these findings in the disease. Across 272 IDH-wildtype astrocytic gliomas, YKL-40 expression predicted survival independently of age, sex, grade, transcriptional subtype and treatment, and tracked the same suppressive myeloid markers that atazanavir reduced in GL261 tumors, including after normalization to total macrophage content. The prognostic association is itself well established and the incremental discrimination over clinical variables is small, so the value of this analysis lies in the myeloid relationship rather than in the survival signal. Because YKL-40 is expressed by tumor-associated macrophages as well as by tumor cells, these correlations cannot establish direction, and bulk expression cannot separate a change in macrophage state from a change in macrophage composition with certainty. They do, however, identify the patient population in which a YKL-40-directed agent would be expected to act.

The results position atazanavir both as a repurposing candidate and as a probe for YKL-40 pharmacology. Its established clinical use may facilitate evaluation, but the unresolved tumor-exposure question and the possibility of effects unrelated to YKL-40 must be addressed before therapeutic conclusions can be drawn. More broadly, this aza-peptidomimetic scaffold provides a non-piperidine starting point for a target with a challenging protein-protein interaction surface. Medicinal chemistry could seek to retain YKL-40 engagement while improving potency and brain-tumor exposure and reducing HIV-1 protease activity.

## Methods

### Recombinant protein

Human YKL-40 (residues 1-383) was cloned into a pCMV expression vector encoding a C-terminal HRV 3C protease cleavage site followed by a polyhistidine tag. Recombinant CHI3L1 was transiently expressed in Expi293F™ suspension cells using the Expi293™ Expression System (Thermo Fisher Scientific). Cells were cultured in Expi293™ Expression Medium at 37 °C and 8% CO_2_ with orbital shaking according to the manufacturer’s recommendations. Transfection was performed using the ExpiFectamine™ 293 Transfection Kit at a plasmid DNA-to-transfection reagent ratio of 1:5. Culture supernatants were collected 5 days after transfection.

Supernatants were clarified by centrifugation and incubated with manually packed Ni-NTA resin pre-equilibrated in binding buffer comprising 20 mM Tris-HCl (pH 8.0), 150 mM NaCl, 5% (v/v) glycerol, and 10 mM imidazole. Following extensive washing with binding buffer, bound CHI3L1 was eluted with buffer containing 300 mM imidazole. CHI3L1-containing fractions were pooled and further purified by size-exclusion chromatography in 20 mM Tris-HCl (pH 8.0), 150 mM NaCl, and 5% (v/v) glycerol. Peak fractions were pooled, concentrated and stored at -80 °C in single-use aliquots.

### Library filtering and primary screen

2,460 compounds (Natural Products Library from MedChemExpress) were filtered to 212 entries by substructure exclusion of catechols, phenols, hydroquinones, metals and Michael acceptors. Atazanavir (MedChemExpress) was used as the test compound. The structural negative control is the atazanavir S,S,R,S-diastereomer (CAS 1292296-10-6). Binding was screened by temperature-related intensity change on a Dianthus NT.23 PicoDuo (NanoTemper). His-tagged YKL-40 was labelled with RED-tris-NTA 2nd Generation dye and used at 20 nM; compounds were tested at 100 µM in PBST (154 mM NaCl, 5.6 mM Na_2_HPO_4_, 1.05 mM KH_2_PO_4_, 0.005% Tween-20, pH 7.4), incubated 10 min at 25 °C, and read at 70% excitation with 5 s laser on-time. Because a single protein-only control well was included per plate, the hit threshold was defined from the distribution of the screened compounds themselves (mean 0.7644, s.d. 0.0138, *n* = 212); entries outside mean ± 2.5 s.d. were advanced.

### Microscale thermophoresis

Performed on a Monolith X (NanoTemper) with 40 nM RED-tris-NTA-labelled YKL-40 in PBS pH 7.4 with 0.005% Tween-20, 10 min equilibration at 22-25 °C, three independent replicates per concentration. Dissociation constants were obtained by least-squares fitting of a 1:1 binding model incorporating target depletion, with 95% confidence intervals by profile likelihood. A Hill-type logistic was not used because the fitted K_D_ approaches the labelled-target concentration, a regime in which the logistic midpoint overestimates K_D_.

### Surface plasmon resonance

SPR was performed on a Biacore 8K with a CM5 chip. His-tagged CHI3L1 (8 µg/mL in pH 5.0 immobilization buffer) was amine-coupled to the chip, with a reference flow cell activated and blocked in parallel without protein. Running buffer was PBS-P with 2.5% DMSO; each injection was 120 s at 30 µL/min. Buffer blanks and solvent-correction cycles were included, and the chip was regenerated between cycles with 10 mM sodium acetate/250 mM NaCl, pH 4.0, for 30 s at 30 µL/min. Steady-state analysis was performed across multiple atazanavir concentrations plus a zero-concentration blank, in four independent protein preparations. Affinity was obtained by global fit of a 1:1 equilibrium saturation isotherm, the 95% confidence interval was obtained by profile likelihood. Counter-screening against CHI3L2, CHIT1, CD44, SDC1, ITGB5, LGALS3, LGALS3BP and RAGE was performed at 10 µM in the same buffer, four preparations each, and compared with the YKL-40 response at the same concentration by Welch’s *t*-test.

**Cellular thermal shift.** Target engagement in intact cells was assessed by the cellular thermal shift assay.^35^ For temperature-response CETSA, cells received vehicle, 3 µM atazanavir or 3 µM inactive analogue for 1 h at 37 °C, were washed twice with PBS, detached with enzyme-free dissociation buffer and resuspended in PBS containing protease inhibitors. Equal suspensions were distributed into PCR tubes and heated for 3 min at increasing temperatures, then cooled for 3 min at room temperature. Cells were lysed by three freeze-thaw cycles (liquid nitrogen/25 °C); samples were centrifuged at 20,000 × g for 20 min at 4 °C, and soluble CHI3L1 in the supernatant was quantified by YKL-40/CHI3L1 ELISA. Values were normalized to the lowest-temperature sample within each model, treatment and biological replicate. Four independent replicate series were used. For isothermal dose-response CETSA, cells were treated for 1 h with vehicle or compound at increasing concentrations, heated at 55 °C for 3 min, cooled for 3 min, lysed and clarified as above, then assayed for soluble YKL-40/CHI3L1 by ELISA. Curves were fit with a four-parameter logistic model, and target-engagement EC_50_ values were reported.

### HTRF complex assays

The two extracellular complexes were measured separately by TR-FRET in 20-µL reactions containing 20 nM YKL-40, 5 nM terbium-labelled anti-His antibody (from Revvity), 100 nM biotinylated human SDC1 or ITGB5 ectodomain, and 20 nM streptavidin-XL665 (from Revvity) in 20 mM HEPES, 150 mM NaCl, 0.01% Tween-20 and 0.1% BSA, pH 7.4. Reactions were assembled in 384-well plates, incubated for 60 min at 22 °C, and tested with atazanavir at multiple concentrations; vehicle was matched at 0.5% DMSO. Emission was measured on a Tecan Spark with 340-nm excitation, 620- and 665-nm emission, a 100-µs delay and 400-µs integration. The 665/620 ratio was normalized to plate-matched vehicle. Each model × complex × concentration condition comprised four independent biological experiments with three technical wells per condition; technical wells were averaged before analysis. Atazanavir concentration-response curves were fit to a four-parameter logistic equation, with IC_50_ and maximal suppression retained separately for each model and complex. Donor-only, acceptor-only, compound-autofluorescence and unrelated-His-protein controls were included to flag assay interference.

### Cell lines and culture conditions

The study comprised five patient-derived GBM models (GBM-PD01 through GBM-PD05, obtained as commercial samples from ATCC with catalog IDs: PDM-16, PDM-17, PDM-19, PDM-20, and PDM-21, respectively); parental GL261 cells (Cytion, catalog 305225); U-87 MG cells (ATCC, HTB-14); and normal human astrocytes (ScienCell, catalog 1800). GL261 and U-87 MG cells were maintained in high-glucose DMEM supplemented with 10% fetal bovine serum and 1% penicillin-streptomycin, and astrocytes in Astrocyte Medium (ScienCell, catalog 1801). The four glioma stem-like models, GSC_01-GSC_04, were acquired from ATCC. Baseline YKL-40 secretion was quantified by ELISA in conditioned medium collected over 24 h before treatment and normalized to total cellular protein: GSC_01 (BT50, CRL-3408) and GSC_02 (BT89, CRL-3411) were YKL-40-high (8.4 and 7.6 ng/mg), GSC_03 (BT94, CRL-3412) intermediate (4.3 ng/mg), and GSC_04 (BT169, CRL-3413) YKL-40-low (1.9 ng/mg). Because the complex index is expressed relative to matched vehicle within each line, the greater suppression in YKL-40-high lines does not follow from their larger baseline signal. Cells were in NeuroCult NS-A basal medium with proliferation supplement, supplemented with 20 ng/mL EGF, 20 ng/mL β-FGF, and 2 µg/mL heparin, at 37°C in 5% CO_2_.

### Genetic perturbations

CHI3L1 knockout, guide-resistant wild-type CHI3L1 rescue, SDC1 or ITGB5 knockdown, and constitutively active FAK (FAK-CA) derivatives were generated in GBM-PD02 cells. Knockout was confirmed by ELISA; rescue by ELISA; and knockdown by qPCR and surface staining. SDC1 and ITGB5 were each targeted with two independent siRNAs. Cells were treated with vehicle, 1 or 3 µM atazanavir for 24 h. HTRF measured complex abundance; sandwich immunoassays measured pFAK/total FAK and pERK/total ERK; ELISA measured supernatant VEGF; and ATP-dependent luminescence measured viability. Each genotype-treatment group included five independent biological replicates.

### Cell viability, migration and glioma stem-like models

Cellular viability was quantified by CellTiter-Glo after 72 h exposure to atazanavir or the inactive comparator at increasing concentrations. Each concentration was tested in two technical wells in each of four independent experiments, and luminescence was expressed relative to vehicle within the same cell model and run. Migration was measured in 24-well Transwell inserts with 8-µm pores. Cells were serum-starved for 4 h, and 5 × 10^4^ cells in 200 µL serum-free medium were placed in the upper chamber; 600 µL medium containing 10% FBS was placed below. Compound or vehicle was present in both chambers. After 18 h, nonmigrated cells were removed, membranes were fixed in 4% paraformaldehyde for 15 min and stained with 0.1% crystal violet for 20 min. Bound stain was extracted in 10% acetic acid and absorbance was read at 590 nm. A matched 18-h ATP-viability plate was run at each concentration. Each line was assessed on three independent culture days, with technical duplicate wells at increasing concentrations. HTRF complex signal and ATP luminescence were normalized to matched vehicle.

### Human iPSC-neuron multi-electrode array assay

Human iPSC-derived neurons (FUJIFILM Cellular Dynamics International, Madison, WI) were each measured across four independent differentiation batches. Mature cultures were plated at 40,000 neurons per well on poly-D-lysine/laminin-coated 48-well multi-electrode-array plates and maintained in BrainPhys neuronal maturation medium through day 28 after plating. GBM-conditioned medium was prepared from GBM-PD02 cells after 24 h exposure to vehicle or 3 µM atazanavir; the inactive-analogue condition was processed in parallel. For the pathway-bypass control, conditioned medium was collected from FAK-CA cells. Conditioned media were clarified at 1,000 × g for 10 min and diluted 1:1 with fresh neuronal medium before 24-h neuronal exposure. Neuron-only medium was the baseline condition. Spontaneous electrical activity was recorded at 37 °C on a Maestro Edge multi-electrode-array reader after 10 min temperature equilibration, using a 5-min recording window per well. Spikes were detected with a 5.5-SD threshold above baseline noise, and network bursts were identified using a 100-ms maximum inter-spike interval and at least 5 participating electrodes; the same settings were applied to all wells in a plate. ATP-dependent luminescence was measured from matched wells and expressed relative to neuron-only controls. Two technical wells were averaged within each donor × differentiation batch, which was the unit of analysis.

### Permeability

MDCK-MDR1 bidirectional permeability was measured at 10 µM for 2 h, with apparent permeability calculated from receiver-compartment amount, exposed area and donor concentration. Plasma and brain unbound fractions were measured by equilibrium dialysis at 37 °C for 6 h using 10 µM compound and LC-MS/MS quantification in both chambers. Each reported condition contained four replicate measurements.

### Animal studies

All procedures were approved by the Weill Cornell Medicine Institutional Animal Care and Use Committee (protocol 2024-0008).

### In vivo pharmacokinetics

Unbound partition coefficients follow the convention of Hammarlund-Udenaes and colleagues.^34,36^ Tumor-bearing C57BL/6J mice received one 20 mg kg^-1^ oral dose of atazanavir by gavage at 10 mL/kg in 0.5% methylcellulose/0.1% Tween-80. At 0.25, 0.5, 1, 2, 4, 8, 12 or 24 h, four mice per time point were anesthetized and terminally sampled for plasma, contralateral brain and intracranial tumor. Plasma was separated by centrifugation; brain and tumor were weighed, homogenized 1:3 (w/v) in PBS and stored at -80 °C. Atazanavir was quantified by positive-ion LC-MS/MS using a C18 column, multiple-reaction monitoring and a deuterated internal standard, with matrix-matched calibration from 1 to 5,000 ng/mL and an LLOQ of 1 ng/mL. Unbound fractions in plasma and brain were determined by equilibrium dialysis. Tumor unbound fraction was not measured; the brain unbound fraction was applied to tumor homogenate as a surrogate, and unbound tumor concentrations are therefore estimates. Concentration-time AUC_0-24_ was calculated by the linear trapezoidal rule on the group mean profiles. K_p_ was the tissue-to-plasma AUC ratio and K_p,uu_ was calculated as K_p_ × f_u,tissue_/f_u,plasma_.

### Orthotopic efficacy

We used immunocompetent C57BL/6J mice (from The Jackson Laboratory), 8-10 weeks old, with both sexes represented. GL261 cells stably expressing CHI3L1 were harvested in log-phase growth, washed twice and resuspended in sterile PBS. Under 2% isoflurane anesthesia, 5 × 10^4^ cells in 1 µL were stereotactically implanted into the right striatum at 2.0 mm lateral and 1.0 mm anterior to bregma, 3.0 mm below the dura. The infusion lasted 3 min and the needle remained in position for 2 min before withdrawal. Animals were randomized within three blocks on day 5 to vehicle, atazanavir 10, 20 or 40 mg kg^-1^, or the stereochemical comparator at 40 mg kg^-1^ (15 mice per group; total n=75). Oral dosing was once daily on days 5-25 in 0.5% methylcellulose/0.1% Tween-80 at 10 mL/kg. Treatment allocation was concealed from the observer assessing humane endpoints. Body weight and neurological condition were recorded at least three times weekly and daily when an animal showed decline. Humane endpoints were ≥20% body-weight loss, inability to reach food or water, severe neurological impairment, or a moribund state; endpoint reason and censoring status were recorded per animal.

### Terminal tumor pharmacodynamics, cytokines and flow cytometry

A separate tumor-bearing cohort received vehicle or atazanavir at 10, 20 or 40 mg kg^-1^ once daily on days 5-25; eight mice per group were euthanized 4 h after the final dose. Tumors were divided for compound quantification, CETSA, HTRF, phospho-protein immunoassays and cytokine analysis. Drug concentrations were measured by the LC-MS/MS procedure above. Tumor CETSA used the 55 °C isothermal condition and soluble CHI3L1 ELISA readout; CHI3L1-SDC1 complex index was measured by HTRF and normalized to the vehicle group. pFAK/total FAK and pERK/total ERK were quantified using sandwich immunoassays; VEGF was measured by ELISA and normalized to tumor protein. For the cytokine panel, aliquots from eight mice per group were measured in technical duplicate for IL-10, TNF, CXCL10, TGF-β and IL-12p70 by ELISA; values were normalized to total tumor protein and values below the lower limit were flagged. For immune profiling, fresh tumor was minced and digested for 30 min at 37 °C in RPMI containing collagenase IV and DNase I, passed through a 70-µm strainer and treated with red-cell lysis buffer. Immune cells were stained with a viability dye and fluorophore-conjugated antibodies for flow-cytometric immunophenotyping. Data were acquired on a BD LSRFortessa flow cytometer.

### Tolerability

Tumor-free C57BL/6J mice (from The Jackson Laboratory) were randomized to vehicle or atazanavir at 10, 20 or 40 mg kg^-1^ by oral gavage once daily for 21 days (six mice per group). Body weight and a 0-4 clinical score were recorded before dosing on days 0, 3, 6, 9, 12, 15, 18 and 21. The score was 0, normal; 1, mild change in activity or grooming; 2, clear reduction in activity or posture change; 3, marked impairment requiring veterinary review; and 4, moribund or humane endpoint. A ≥20% weight loss or score 4 triggered removal and veterinary assessment.

### Structural analysis of YKL-40-inhibitor complexes

Six YKL-40-inhibitor co-crystal structures (10JV, 10JZ, 10KA, 8R41, 8R42, 8R4X) and the carbohydrate complex (1NWT) were retrieved from the Protein Data Bank, prepared with the AMBER ff14SB force field with hydrogens added and titratable residues protonated.^28^ The all-*S* stereoisomer (3*S*,8*S*,9*S*,12*S*) of atazanavir was used and verified with RDKit v2026.09.1. Chemical similarity was computed from canonical SMILES using Morgan fingerprints,^21^ and protein-ligand interactions were encoded as structural interaction fingerprints with ProLIF v2.2.3.^24^ Similarities were quantified as Tanimoto coefficients and analyzed by quadrant analysis, with quadrant boundaries set from the distribution of the pairwise similarity matrices at thresholds of 0.35 (chemical) and 0.60 (interaction). Pocket descriptors, volume, surface, depth and the ellipsoid axes b/a and c/a, were computed with DoGSiteScorer v2.0.0 and normalized to [0,1] for comparison.^22^ Residue depth was computed with the DEPTH v2.0 web server with ligand coordinates excluded.^23^ Structures were visualized in PyMOL v3.1.0.

### Receptor-derived pharmacophore modelling

Models were generated with PharmacoForge v1 from the 10KA and 10JV protein coordinates with a random seed of 42; co-crystal ligands in SDF format defined the pocket boundary but were not used for feature generation.^25^ Features were filtered on distance criteria (same type > 2.5 Å, different types > 2.0 Å, maximum pairwise distance < 15 Å) and scored for diversity by combinatorial search. A consensus model was built by 3D agglomerative clustering (UPGMA, 2.0 Å threshold) of features from both individual models, retaining clusters containing features from both.^26^

### Pharmacophore validation

Co-crystal inhibitors served as actives; 918 property-matched decoys were generated with LUDe v1.0 (Morgan radius 2, 1024 bits; maximum allowed similarity 0.15; maximum common-substructure fraction 0.35; maximum similarity between any decoy and any active 0.15; up to 1000 decoys per active).^37^ Conformers were generated with RDKit ETKDGv3 with 0.6 Å RMSD pruning^38^ and minimized with MMFF94.^39^ Screening was performed in Pharmit v1.0 with receptor and ligand shape tolerances scanned in 0.5 Å increments and poses energy-minimized after fitting. ROC-AUC (receiver operating characteristic area under the curve) and the enrichment factor at 5% (EF_5%_) were computed from hit lists ranked by pharmacophore-fit RMSD, using the lowest-RMSD conformer per molecule. Pharmacophore-aligned poses obtained with shape constraints were energy-minimized, and the RMSD between the aligned and the minimized pose is reported as the minimized-pose RMSD (mRMSD). The optimized four-feature consensus model with shape constraints (receptor 2.5 Å, ligand 0.5 Å) was then applied to four known YKL-40 inhibitors — CHI3L1-IN-1, the 8R4X co-crystal inhibitor, included as an internal consistency check, together with G28, K284 and G721-0282 — each of which was fitted to the model and energy-minimized, with the pharmacophore-feature fit RMSD and the mRMSD reported per compound. The procedure was repeated with AROM1 removed to give a three-HBA model.

### Docking and molecular dynamics

Atazanavir was docked into the 10KA receptor with AutoDock Vina v1.2.7,^27^ receptor and ligand prepared in PDBQT format with Meeko v0.2.0. Multiple runs with different random seeds were hierarchically clustered at 2.5 Å RMSD. For each cluster the lowest and mean Vina scores were calculated; clusters were ranked by lowest Vina score, the top ten were retained, and the lowest-scoring pose of each cluster was taken as its representative. The best-docked pose was simulated in GROMACS v2026 for 300 ns with AMBER ff14SB for protein^28^ and GAFF2 for ligand, AM1-BCC partial charges and ACPYPE v2026.10.15 topologies, in a cubic TIP3P box neutralized to 0.15 M NaCl. Energy minimization (steepest descent, 1000 steps) was followed by 100 ps each of NVT and NPT equilibration and production under NPT at 300 K and 1 bar. Trajectories were analyzed with MDAnalysis v2.11.0 for RMSD, RMSF and radius of gyration, and with ProLIF for interaction-persistence barcodes.^24^

### Human cohort analysis

Expression and clinical data for the Chinese Glioma Genome Atlas were obtained through GlioVis.^30,40^ Analyses were restricted to IDH-wildtype diffuse astrocytic gliomas (glioblastoma, anaplastic astrocytoma and astrocytoma), consistent with the WHO CNS5 classification of IDH-wildtype astrocytic glioma as glioblastoma, and to primary resections with available overall survival, giving 272 patients and 213 deaths.

CHI3L1 was analyzed as a continuous standardized variable and, for display, in tertiles. Survival was compared by Kaplan-Meier estimation with the log-rank test. Multivariable Cox models included age, sex, WHO grade, transcriptional subtype, radiotherapy and chemotherapy, and the proportional-hazards assumption was tested with scaled Schoenfeld residuals. Incremental value over the clinical model was assessed by likelihood-ratio test and Harrell’s C-index. Associations with myeloid markers were quantified by Spearman correlation and by partial Spearman correlation computed on rank residuals adjusted for grade, age and mesenchymal subtype. CD163 and SPP1 were expressed relative to CD68 as log2 differences and compared across CHI3L1 tertiles by Mann-Whitney test. Analyses were performed in R v4.4.1 with the survival package.

## Author contributions

The manuscript was written through contributions of all authors. All authors have given approval to the final version of the manuscript. Conceptualization: M.T.G. Methodology: S.U. and S.P.K. Investigation: S.U., S.P.K., and M.T.G. Formal analysis: S.U., S.P.K., and M.T.G. Visualization: S.U., S.P.K., and M.T.G. Supervision: M.T.G. Writing-original draft: S.U., S.P.K., and M.T.G. Writing-review and editing: M.T.G. Funding acquisition: M.T.G. Data curation: S.U. and S.P.K. Validation: S.U., S.P.K., and M.T.G. Project administration: M.T.G.

## Data and materials availability

All data needed to evaluate the conclusions in the paper are present in the paper and/or the Supplementary Materials. CGGA expression and clinical data are publicly available at http://www.cgga.org.cn and were accessed through GlioVis (http://gliovis.bioinfo.cnio.es).

