## Supporting Information for "Atazanavir, an FDA-approved antiretroviral, blocks the YKL-40/syndecan-1 axis and extends survival in a glioblastoma model"

^*^Corresponding author: Moustafa T. Gabr, PhD.
Email: [mg5065@cumc.columbia.edu](mailto:mg5065@cumc.columbia.edu)

### **Supplementary Figures**

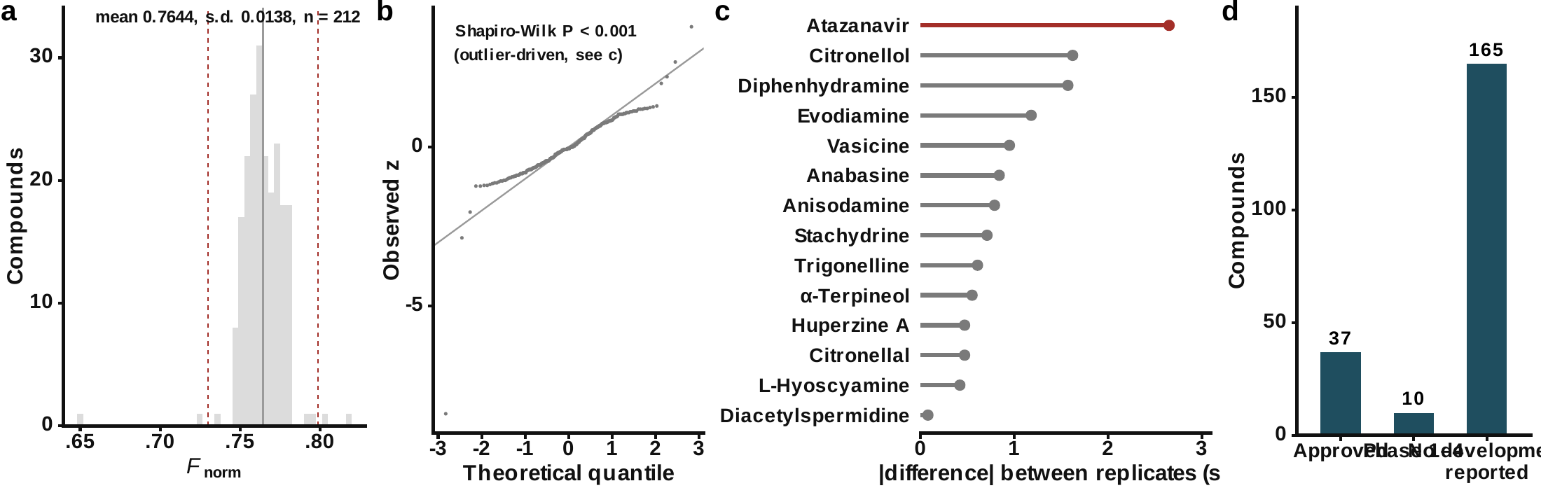

**Figure S1. Screen quality control and composition of the compound deck.** **A**, Distribution of normalized fluorescence across the 212 screened entries; solid line, mean; dashed lines, mean ± 2.5 s.d. **B**, Normal quantile-quantile plot of the same data. The distribution deviates from normality because of the hit outliers themselves; the ±2.5 s.d. window is therefore used as a descriptive ranking threshold and not as a probabilistic false-positive control.

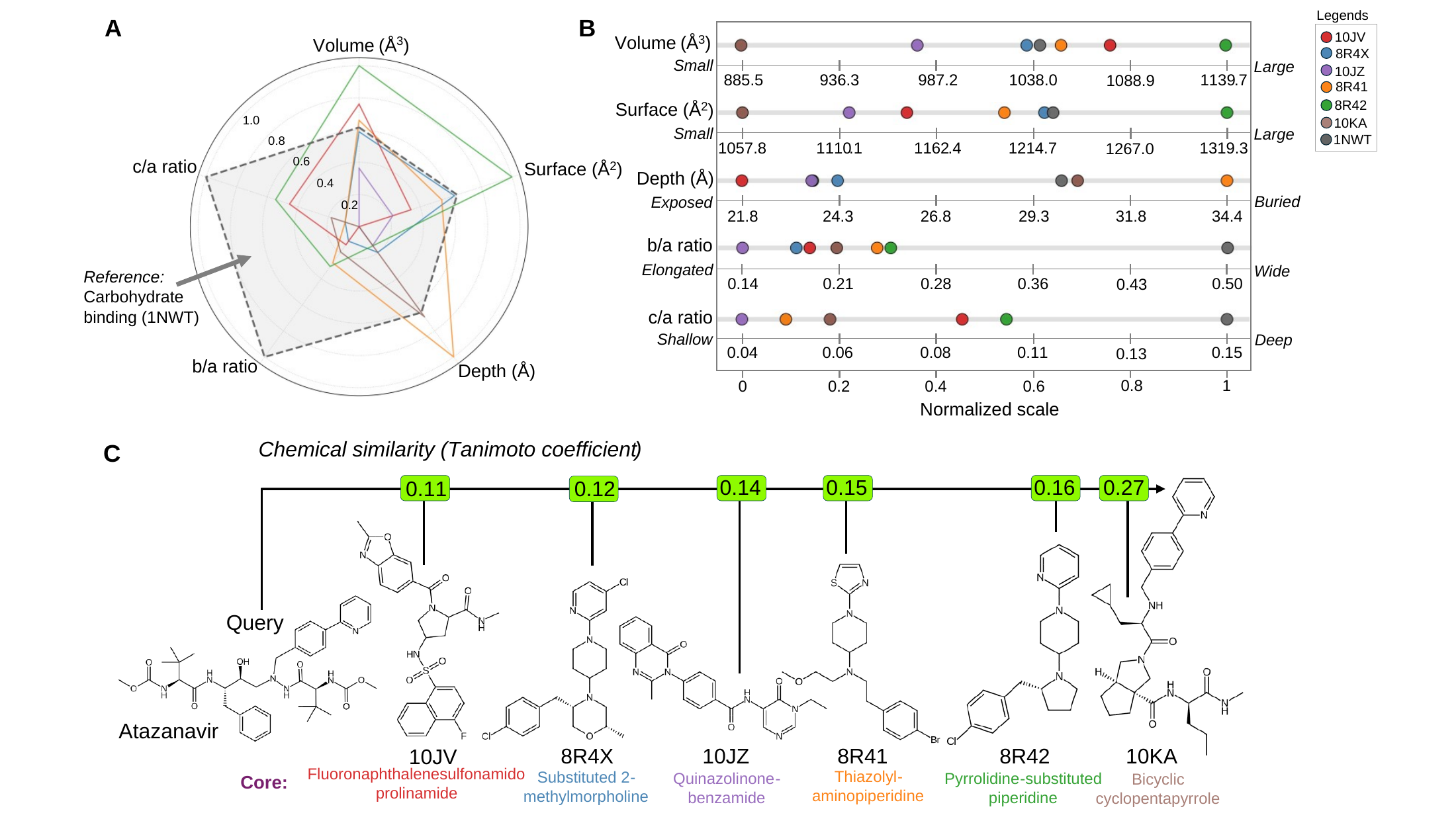

**Figure S2. Chemical and structural characteristics of the YKL-40 co-crystal inhibitors and the ligand-binding site.** **A**, Spider plot comparing five pocket descriptors (volume, surface area, depth, b/a and c/a ratios) across six YKL-40-inhibitor complexes, with the YKL-40-carbohydrate complex (1NWT) as the reference. **B**, Normalized distributions of the five pocket descriptors across the seven PDB structures, showing the relative position of each structure within the observed descriptor range. Each structure is identified by a distinct color as indicated; the interpretation of positions near 0 and 1 is annotated at the left and right of each axis, for example, lower and higher normalized b/a values represent more elongated and wider pocket geometries, respectively. **C**, Chemical structures of the six YKL-40 co-crystal inhibitors, illustrating their distinct chemical classes and low chemical similarity to atazanavir (Morgan fingerprint Tanimoto coefficient *T*_c_ = 0.11-0.27).

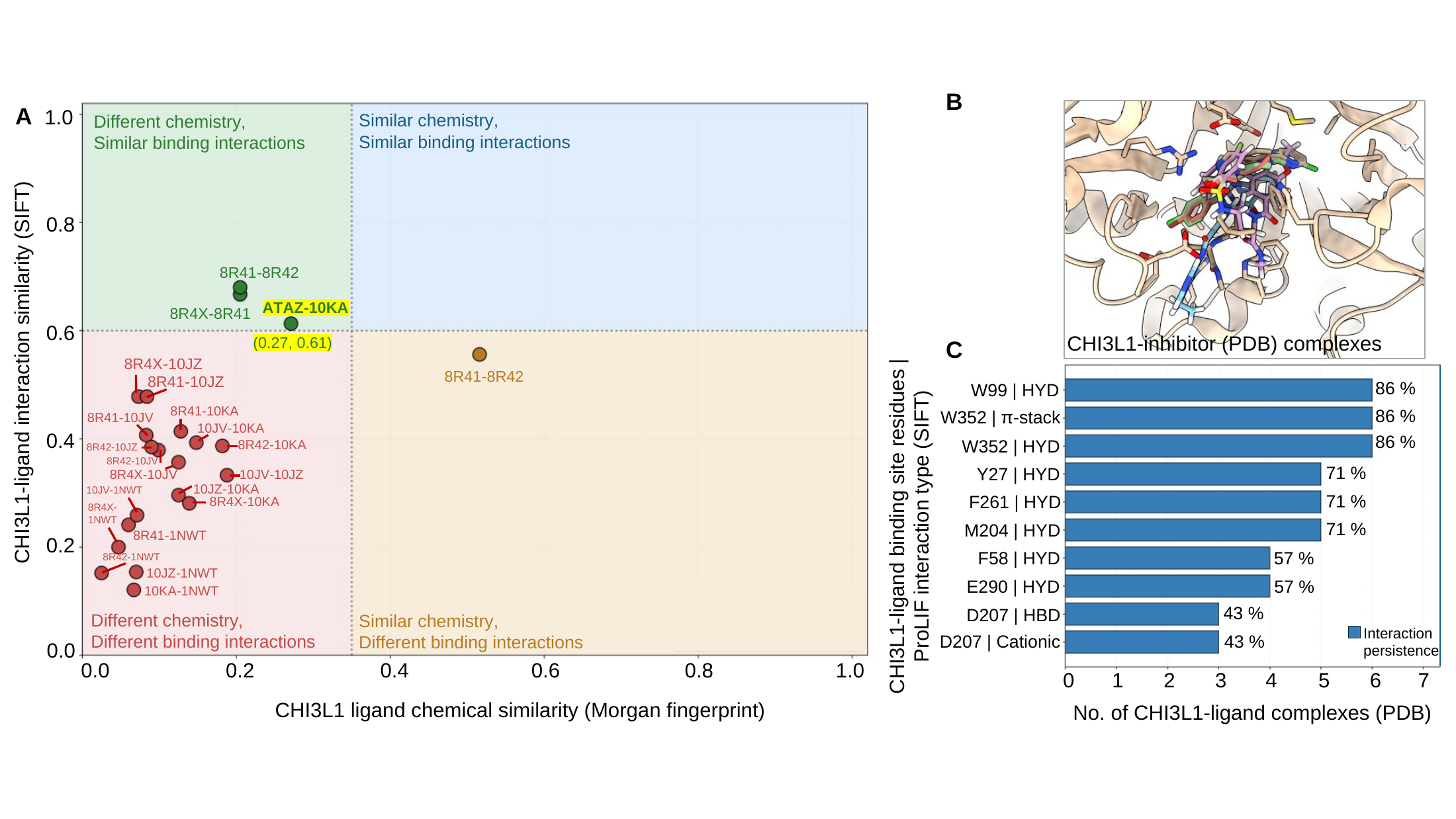

**Figure S3. Binding modes and interaction patterns of the YKL-40 co-crystal inhibitors.** **A**, Quadrant analysis comparing pairwise chemical similarity (Morgan fingerprints) with protein–ligand interaction similarity (structural interaction fingerprints) among the YKL-40-inhibitor complexes. Thresholds of *T*_c_ = 0.35 (chemical) and 0.60 (interaction) define the quadrant boundaries. The analysis was performed on pairwise comparisons among the co-crystal complexes; the docked atazanavir–10KA comparison was subsequently added to locate atazanavir within this similarity landscape. **B**, Binding modes of the six co-crystal inhibitors within the ligand-binding site. **C**, Residue-level interaction patterns across the seven YKL-40-ligand complexes, represented as ProLIF structural interaction fingerprint features; the ten most frequent residue-level interaction types are shown.

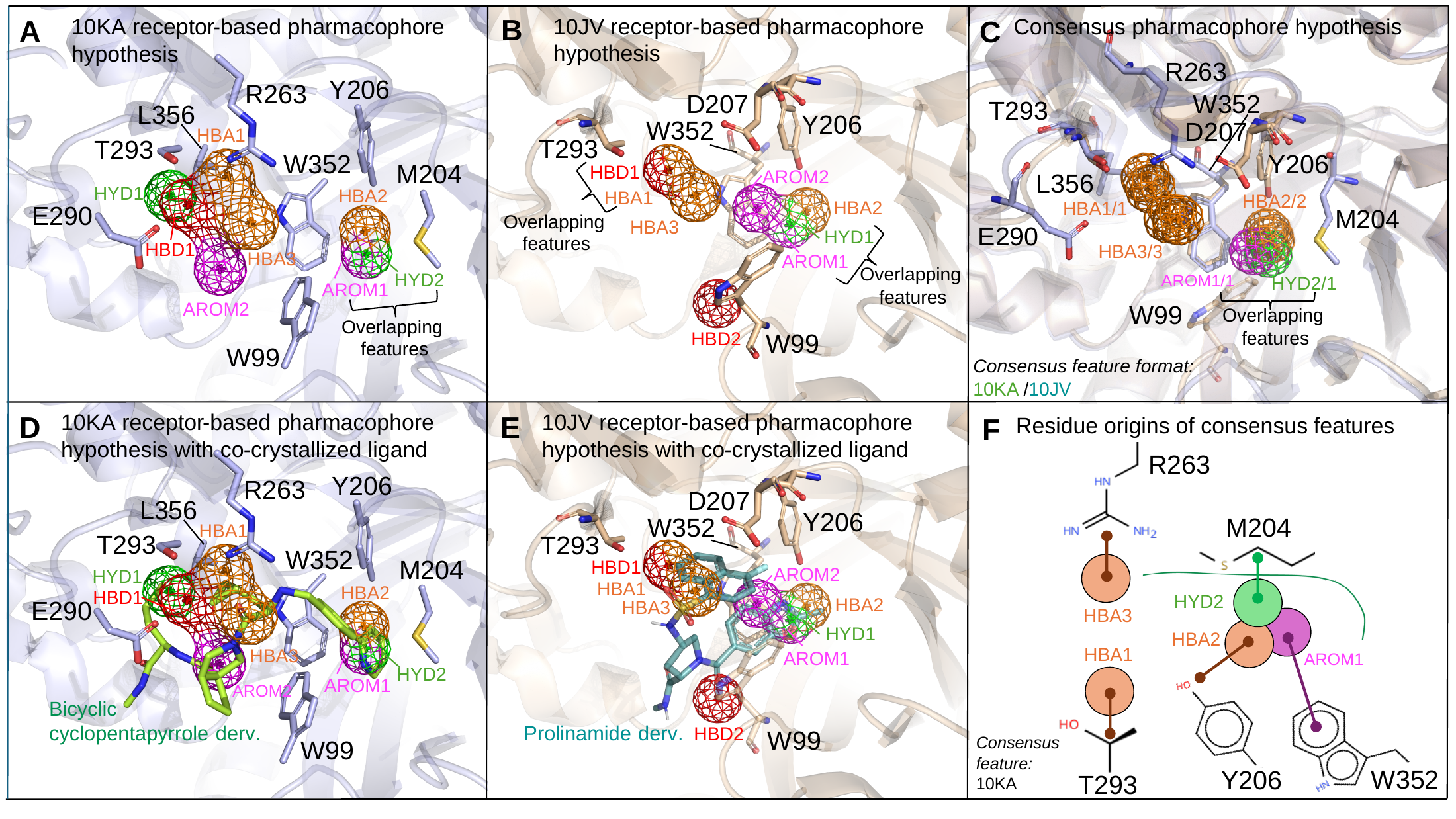

**Figure S4. Receptor-derived pharmacophore hypotheses and their residue origins.** Pharmacophore models generated from the 10KA and 10JV receptors, the five-feature consensus hypothesis obtained by hierarchical agglomerative clustering, and the assignment of each consensus feature to the binding-site residue from which it derives.

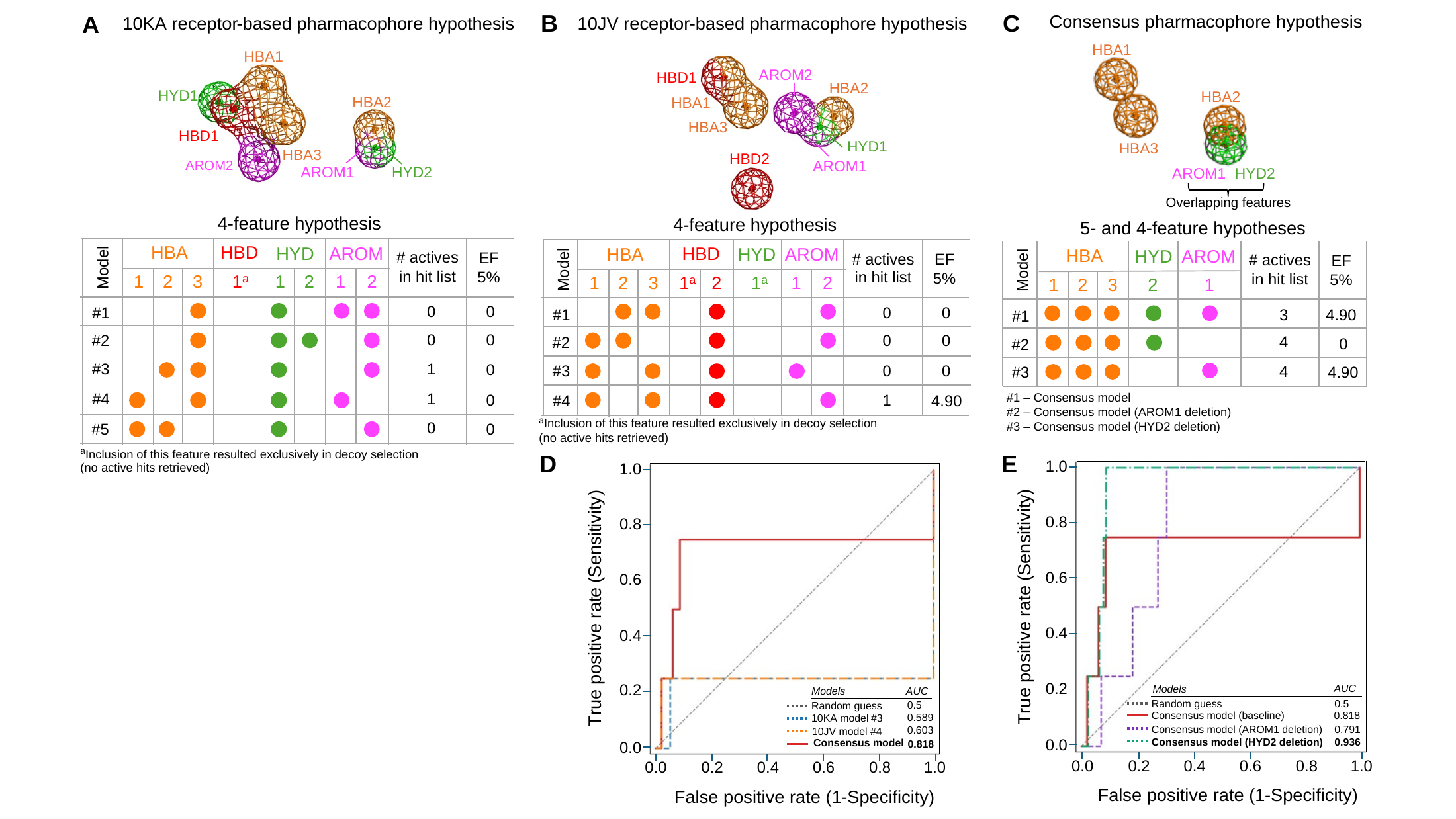

**Figure S5. Evaluation of receptor-derived pharmacophore models for YKL-40-inhibitor recognition.** **A**, The eight-feature 10KA receptor-derived model. **B**, The eight-feature 10JV receptor-derived model. **C**, The five-feature consensus model. Each model is accompanied by a table of the four- and five-feature hypotheses generated in the second round of evaluation by 3D clustering; presence of a feature is marked by a dot colored by feature type, and the number of actives recovered and the enrichment factor at 5% (EF_5%_) are reported for each. The feature naming scheme of the 10KA model was adopted for the consensus model. Features marked ^a^ gave exclusive enrichment of decoys with no actives in the first round of model generation; these unfavourable features were excluded in the second round, and the corresponding entries are left blank. **D**, ROC-AUC comparison of the best-performing four-feature models derived from the individual 10KA and 10JV hypotheses (best model only shown) and from the consensus hypothesis. **E**, ROC-AUC comparison of the consensus model, the consensus model with AROM1 deleted, and the consensus model with HYD2 deleted.

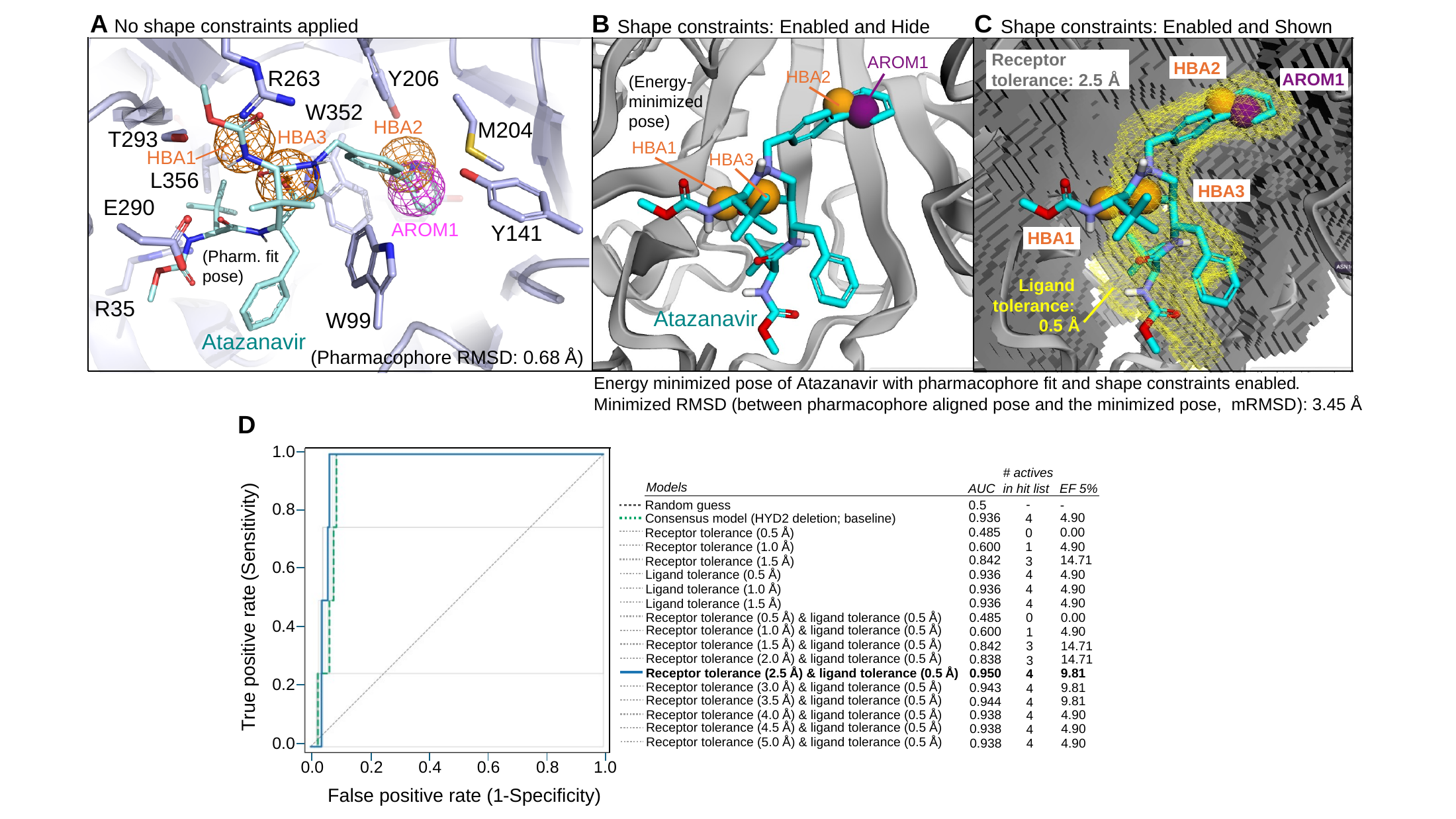

**Figure S6. Pharmacophore fitting of atazanavir and evaluation of shape constraints.** **A**, Fit of atazanavir to the four-feature consensus model (HBA1, HBA2, HBA3, AROM1) without shape constraints. **B**, Fit with shape constraints enabled but hidden for visualization. **C**, Fit with shape constraints displayed as meshes representing the receptor exclusion and ligand inclusion regions. The RMSD between the pharmacophore-aligned and energy-minimized atazanavir poses (mRMSD) was 3.45 Å. **D**, ROC-AUC of the four-feature consensus model (HYD2 deleted) across ligand tolerances of 0–1.5 Å and receptor tolerances of 0-5.0 Å in 0.5 Å increments. The best-performing model, at receptor and ligand tolerances of 2.5 Å and 0.5 Å, achieved an ROC-AUC of 0.950, recovered all four actives, and yielded an EF_5%_ of 9.81, corresponding to two actives among approximately 47 molecules in the top 5% of the ranked hit list.

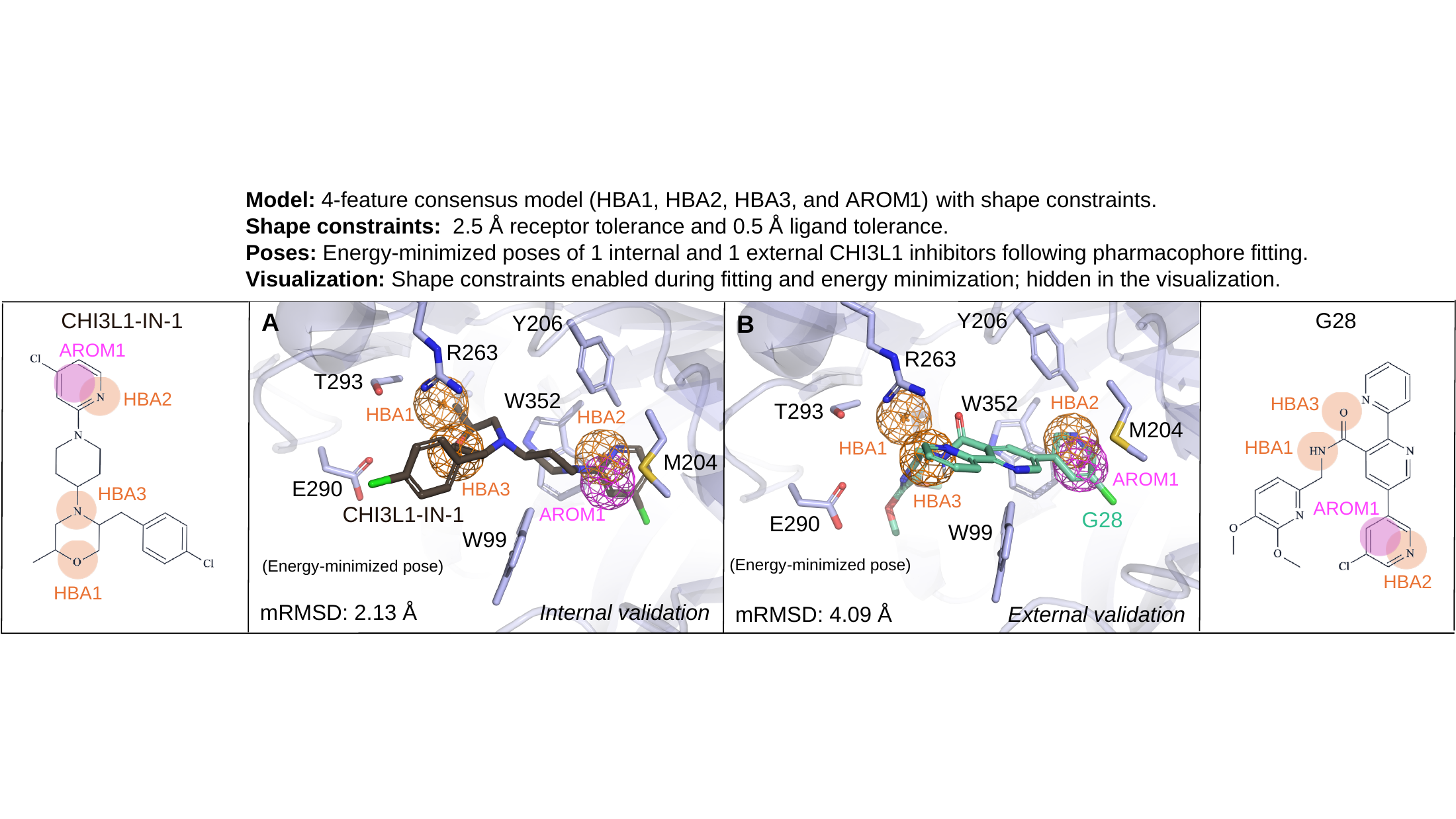

**Figure S7. Shape-constrained pharmacophore fitting of internal and external YKL-40 inhibitors using the four-feature consensus model.** Fitting of inhibitors to the four-feature consensus model (HBA1, HBA2, HBA3, AROM1, shape constraints enabled). **A**, CHI3L1-IN-1, the co-crystal inhibitor of the 8R4X structure, included as an internal check of pharmacophore feature consistency. **B**, G28. Pharmacophore-fitted and energy-minimized poses are shown with the corresponding mRMSD. K284 and G721-0282 could not be fitted to this model.

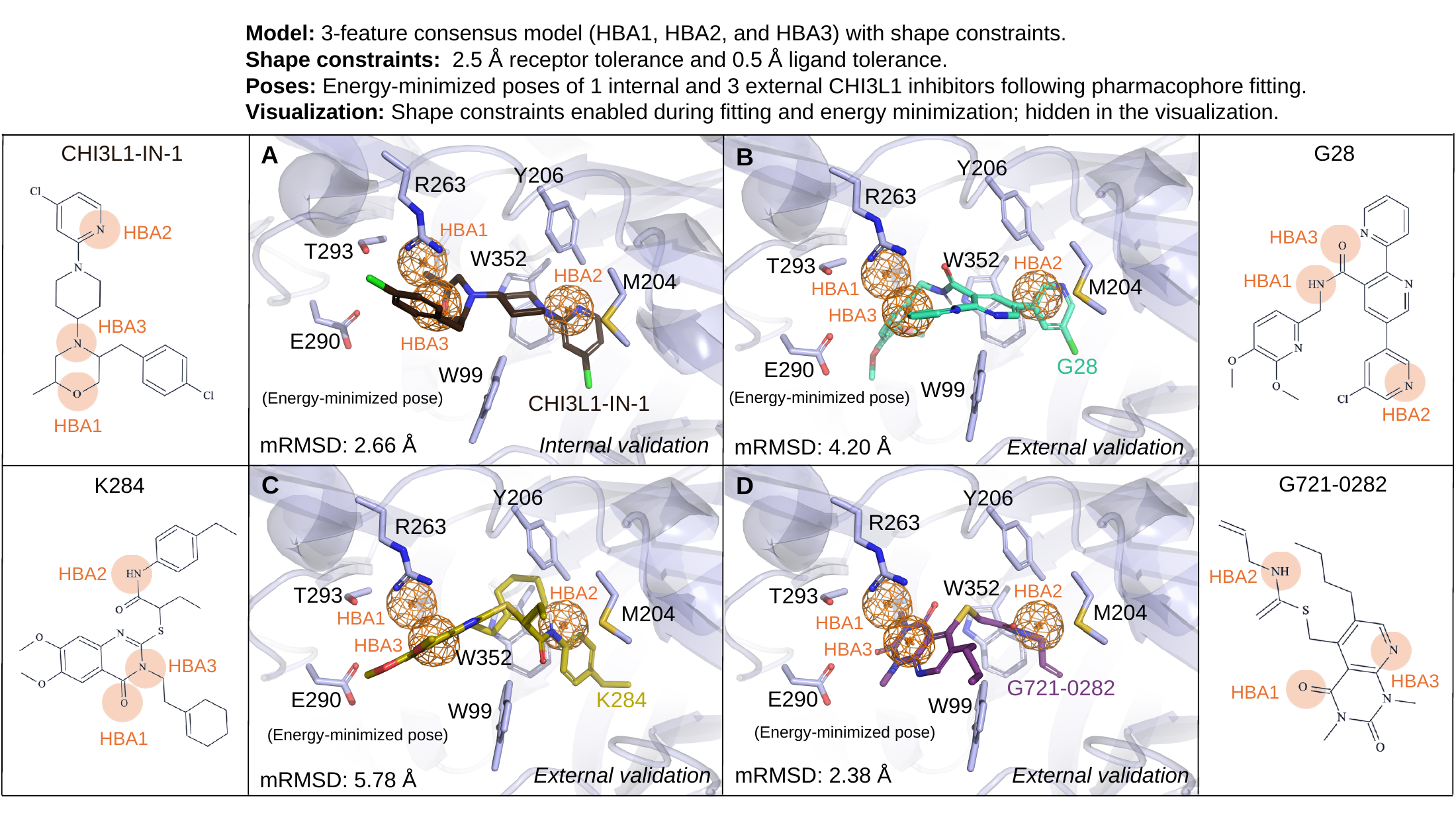

**Figure S8. Shape-constrained pharmacophore fitting using the three-feature consensus model.** Fitting of three external YKL-40 inhibitors (G28, K284 and G721-0282) to the three-feature consensus model (HBA1, HBA2, HBA3, with AROM1 deleted and shape constraints enabled). Pharmacophore-fitted and energy-minimized poses of **A**, CHI3L1-IN-1, included as an internal consistency check, **B**, G28, **C**, K284 and **D**, G721-0282, each with its mRMSD. The 2D structures are shown with the three HBA features mapped onto them.

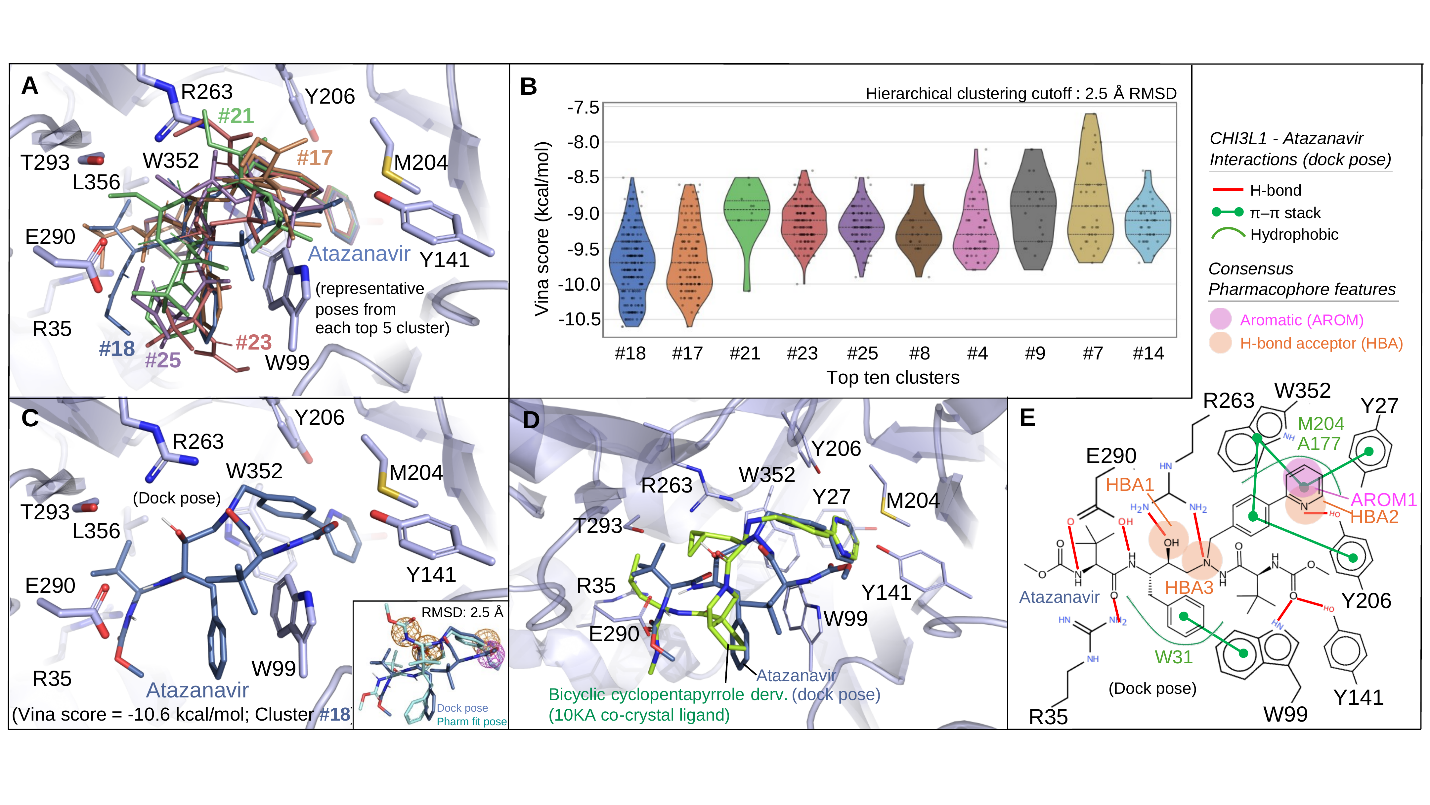

**Figure S9. Docking of atazanavir into the YKL-40** **ligand-binding site.** **A**, Binding modes of atazanavir within the cleft; representative poses from each of the top five clusters are shown as thin sticks in distinct colours, labelled by cluster number. **B**, Distribution of Vina scores across the top ten clusters identified by hierarchical clustering at a 2.5 Å RMSD cutoff. **C**, Representative pose from the top-ranked cluster (#18; Vina score -10.6 kcal mol^-1^; blue). Inset, comparison with the pharmacophore-fitted pose (RMSD 2.5 Å; cyan). **D**, Superposition of the best docked atazanavir pose (blue) with the 10KA co-crystal inhibitor (bicyclic cyclopentapyrrole derivative; green), showing similar orientations within the cleft. **E**, Two-dimensional interaction map of the docked pose. Interaction types and consensus pharmacophore features are indicated in the legend.

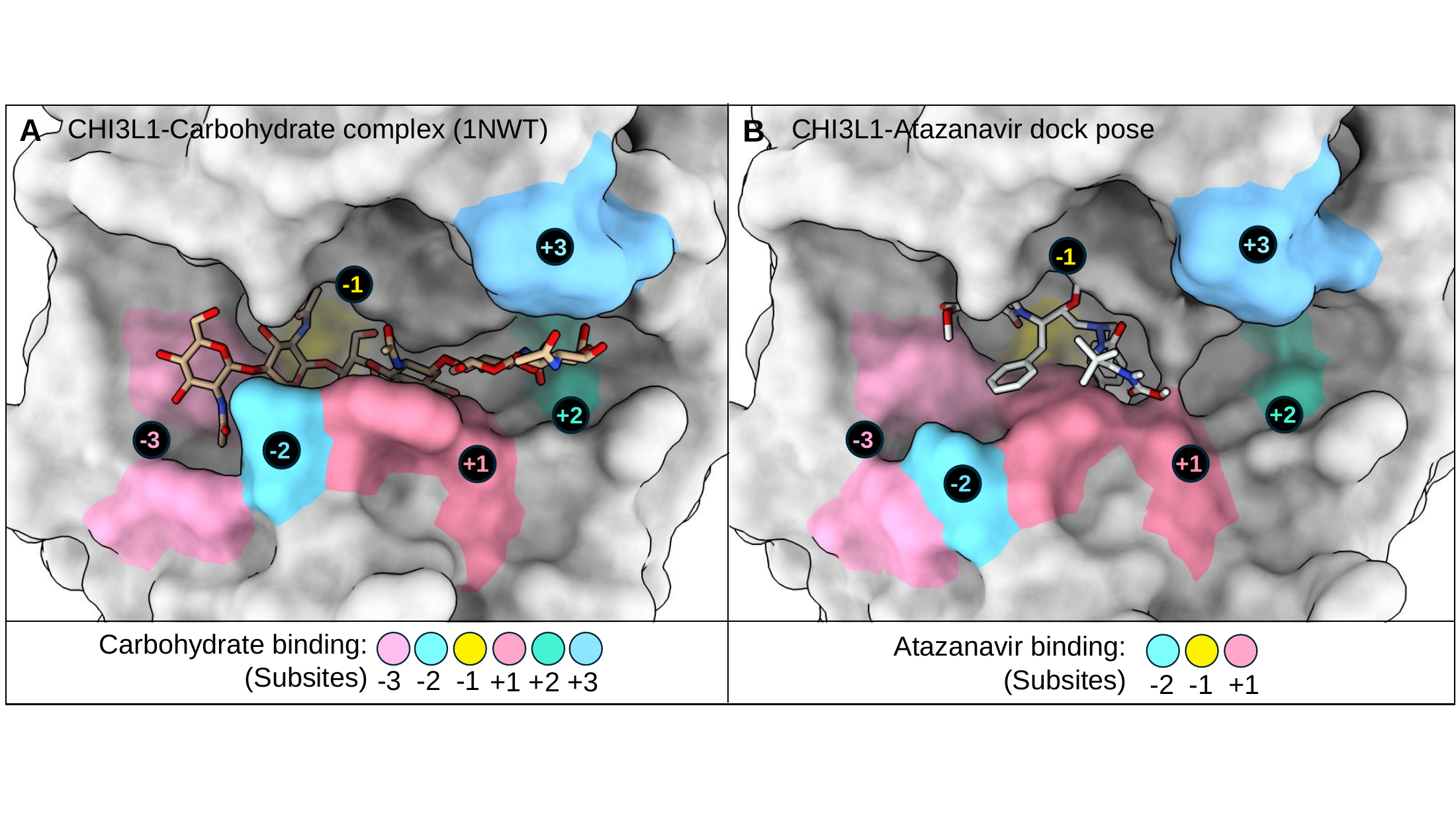

**Figure S10. Comparison of the carbohydrate and atazanavir binding subsites in YKL-40.** **A**, Crystal structure of the YKL-40-carbohydrate complex showing extended binding of the oligosaccharide across subsites −3 to +3 of the ligand-binding site. **B**, The docked pose of atazanavir occupying subsites -2 to +1. Subsites are distinguished by color to illustrate the spatial distribution of the carbohydrate- and atazanavir-binding regions.

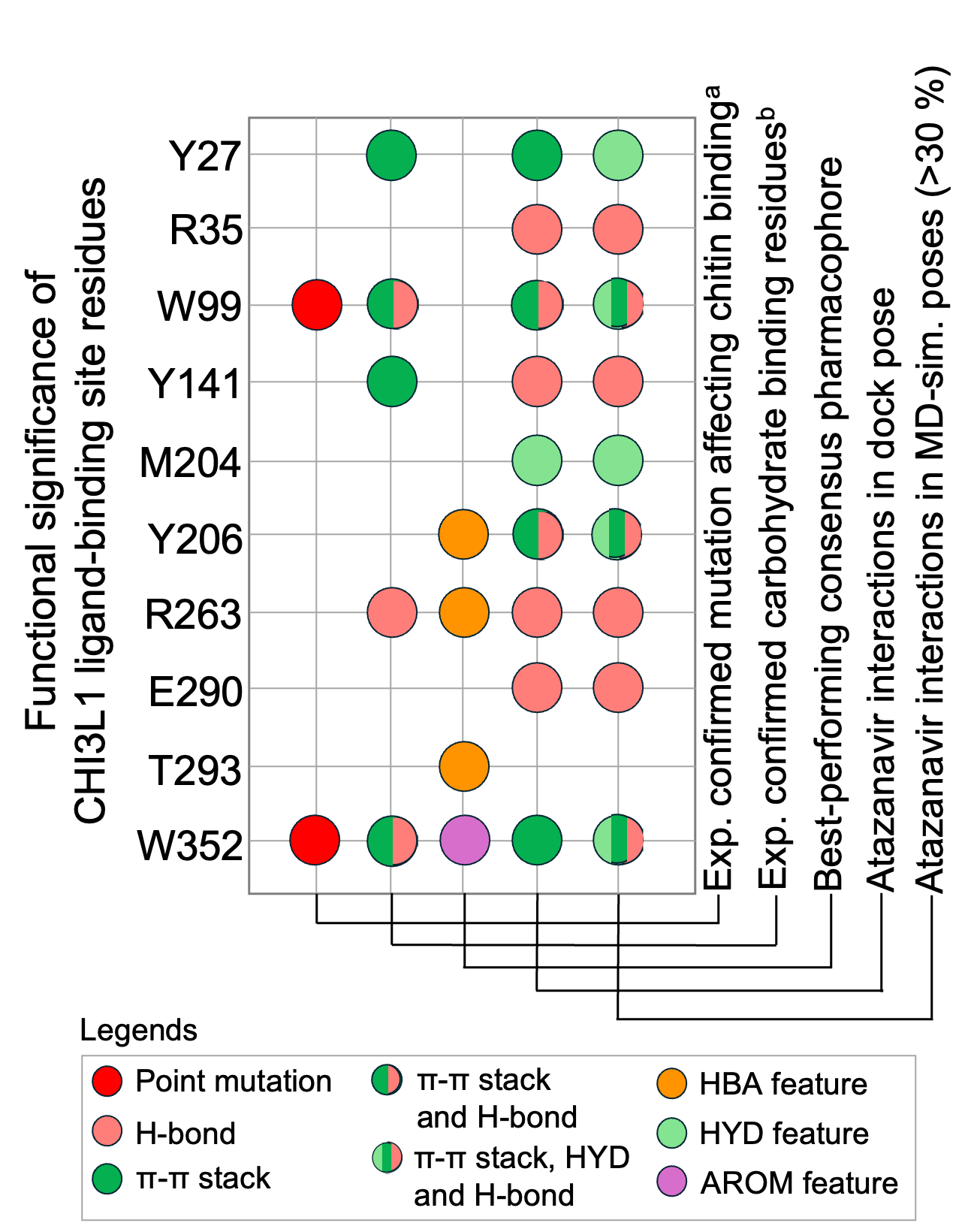

**Figure S11. Functional significance of YKL-40 ligand binding-site residues in relation to atazanavir binding:** Residue-level graphical summary of the functional and structural roles of YKL-40 ligand-binding-site residues. The colored dots represent different types of information, including experimentally tested YKL-40 point mutations, YKL-40-ligand interaction types derived from crystallographic and predicted complexes, and computationally derived pharmacophore feature types, as indicated in the legends.

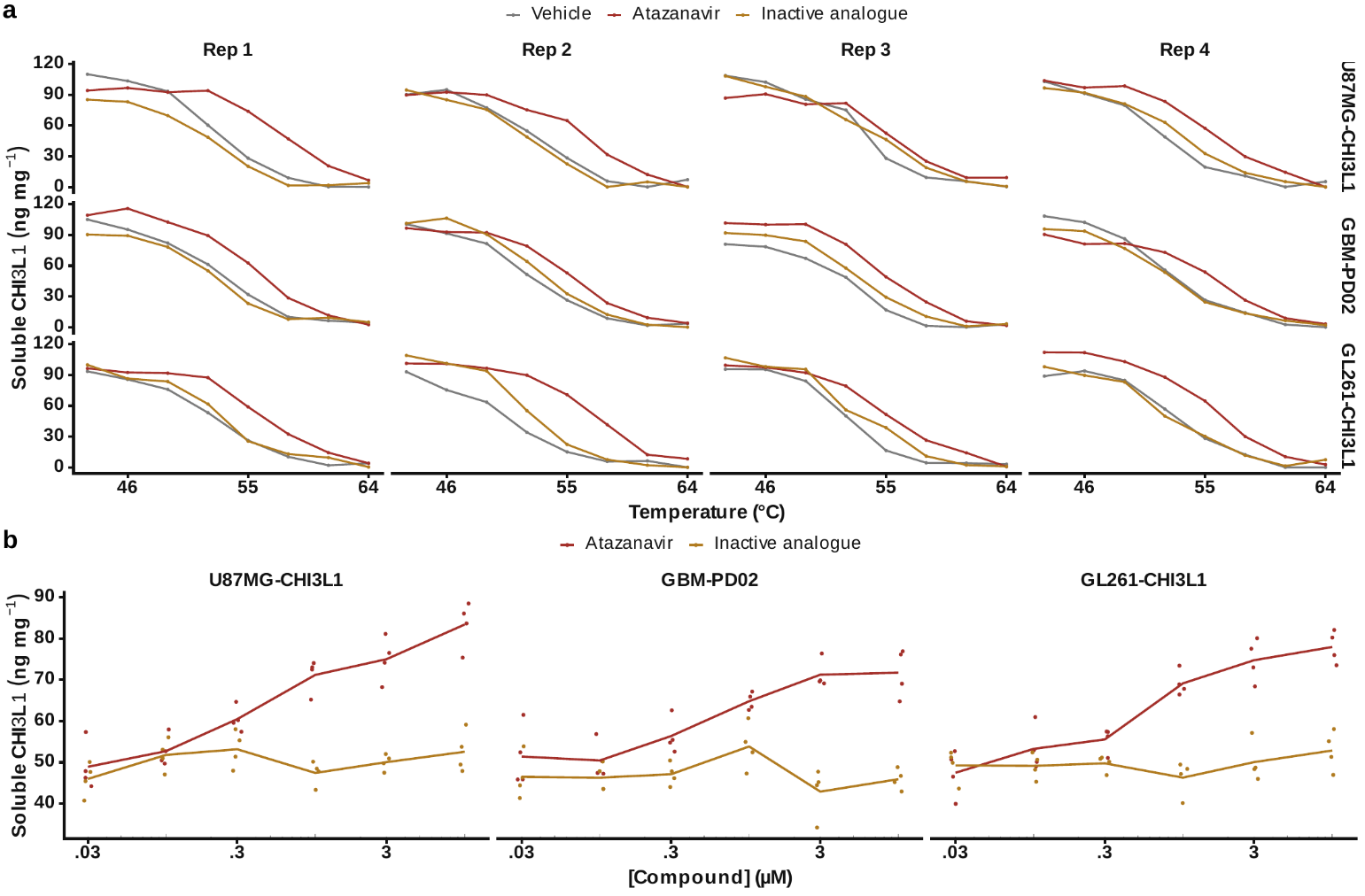

**Figure S12. Cellular thermal shift, all replicates.** **A**, Individual melting curves for each of four biological replicates in three models under vehicle, atazanavir (3 µM) and inactive analogue (3 µM). **B**, Thermal stabilization at 55 °C across the full concentration range for atazanavir and the inactive analogue; points are individual biological replicates, lines connect means.

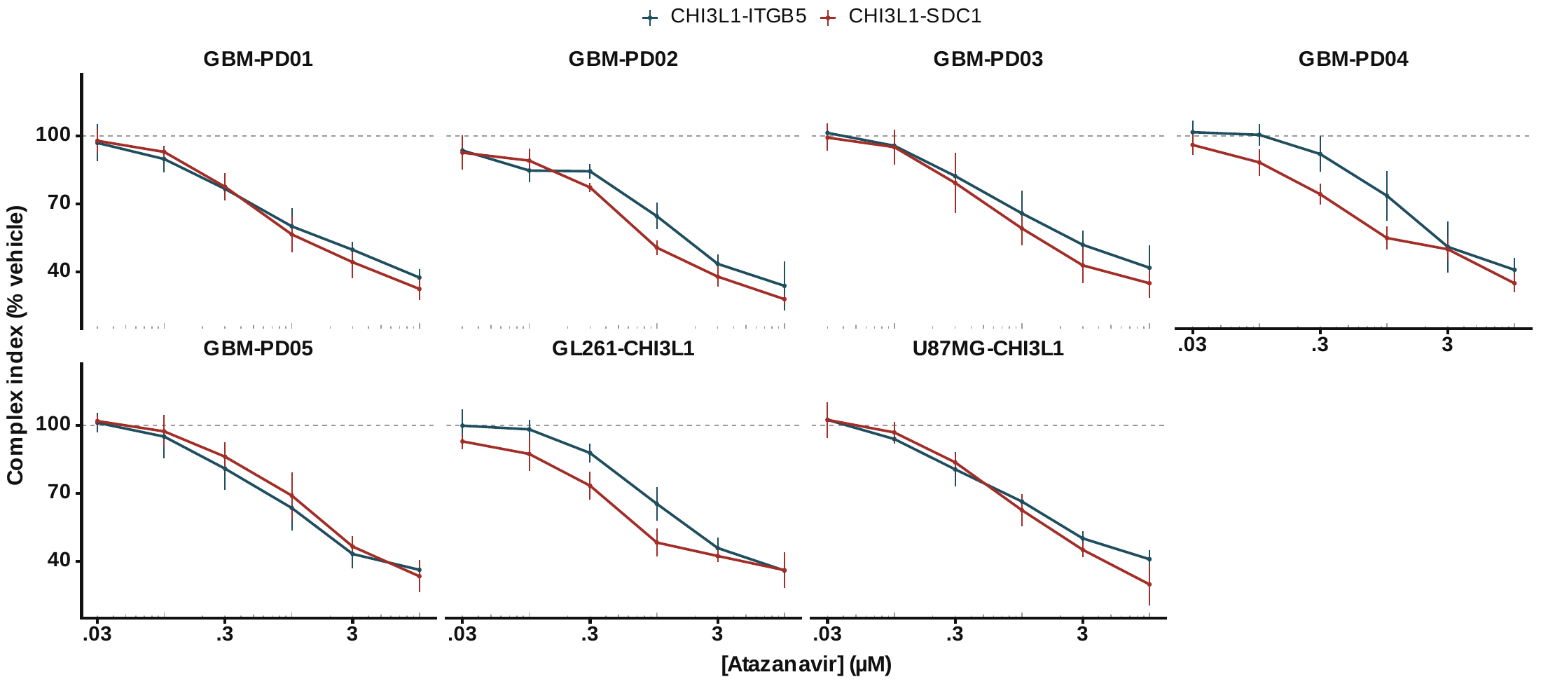

**Figure S13. YKL-40 partner-complex disruption in each model.** YKL-40-SDC1 and YKL-40-ITGB5 complex index against atazanavir concentration in all seven models. Points are means of four biological replicates, error bars s.d.

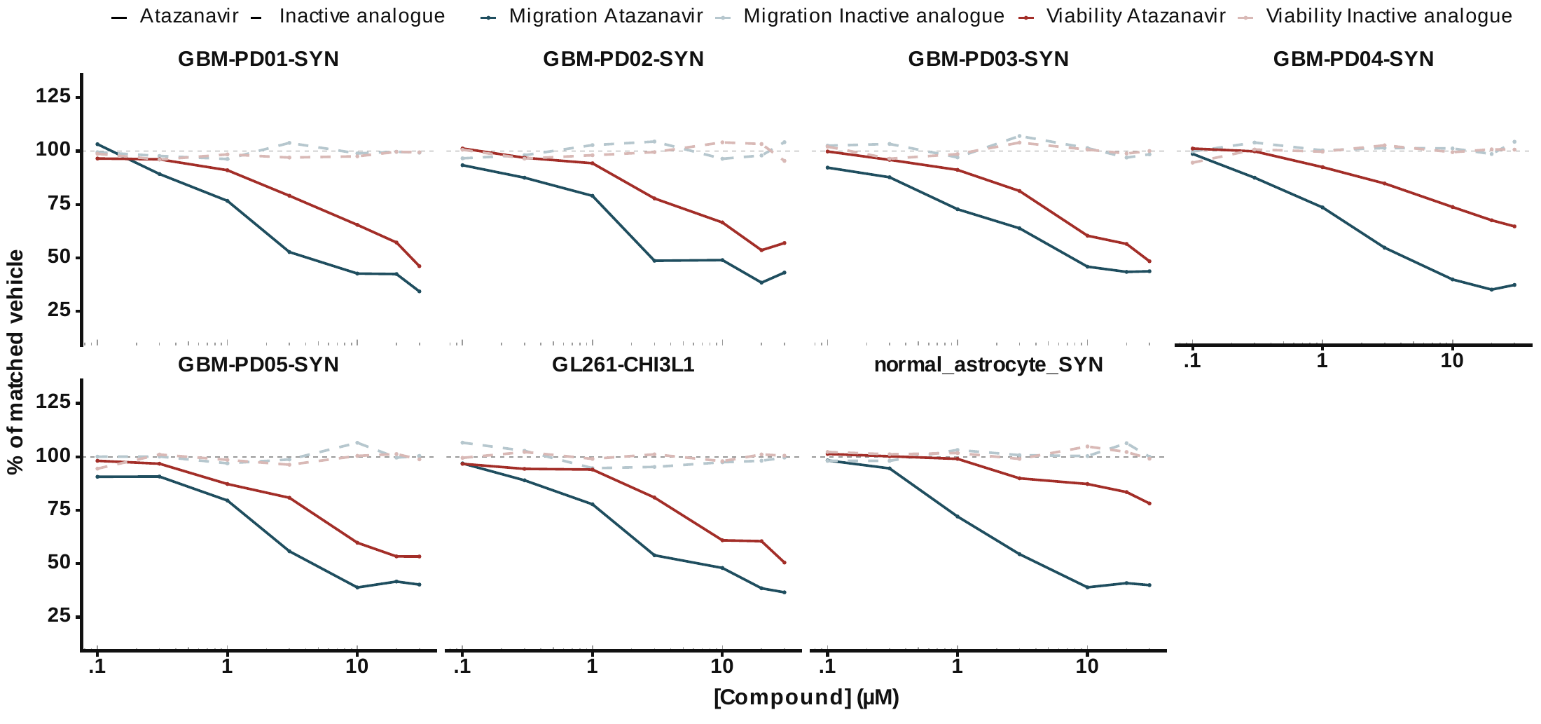

**Figure S14. Viability and migration in each model, with inactive-analogue controls.** ATP viability and transwell migration against compound concentration in five patient-derived lines, GL261 and normal human astrocytes. Solid lines, atazanavir; dashed lines, inactive analogue.

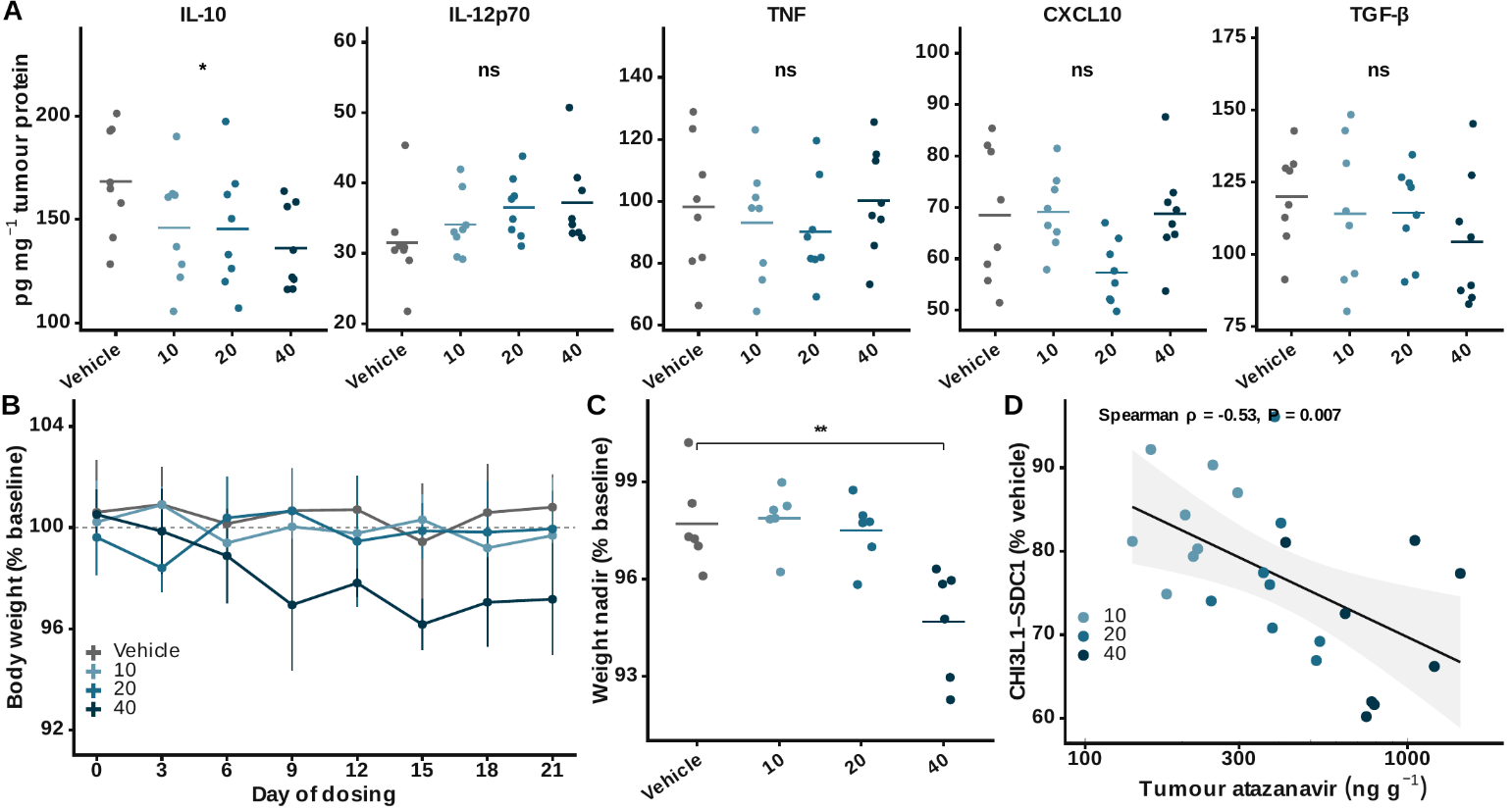

**Figure S15. Intratumoral cytokines, tolerability and exposure-response.** **A**, Cytokine concentrations in terminal tumor lysate (n = 8 per group). **B**, Body-weight trajectories during 21 days of daily dosing in tumor-free mice (n = 6 per group). **C**, Worst on-study weight per animal. **D**, Tumor atazanavir concentration against YKL-40-SDC1 complex index in individual treated animals; line, linear fit with 95% confidence band.

#### **Supplementary Notes**

#### **Supplementary Note 1. Chemical and structural diversity of the YKL-40 ligand-binding site**

We examined the chemical similarity of atazanavir to the 6 PDB YKL-40 inhibitors (Figure S2C) and compared their binding-site properties using the YKL-40-carbohydrate complex as the reference structure (Figure S2A,B). The 6 PDB inhibitors represent distinct chemical classes, and atazanavir exhibited low chemical similarity with them (Tanimoto coefficient *T*_c_ = 0.11 to 0.27) (Figure S2C), indicating the absence of a close chemical analogue from which to infer the atazanavir binding mode directly. We next studied the binding pocket characteristics using volume, surface area, depth and ellipsoid axis ratios, to characterize how YKL-40 accommodates chemically diverse scaffolds (Figure S2A,B). Crystallographic studies showed that YKL-40 consists of a 43 Å long, deep binding cleft with nine binding subsites lined with aromatic residues, suitable to bind the glycan units of carbohydrate^11^. The computed volume (~1000 to 1100 Å^3^) and surface area (~1,100 to 1,300 Å^2^) across the YKL-40-inhibitor complexes indicate the presence of a long, exposed surface groove suitable to fit linear oligomers and small-molecule inhibitors (Figure S2B). The depth varied considerably across the complexes (Figure S2A,B), potentially reflecting conformational differences in the flexible loops surrounding the cleft. Structural analysis of the YKL-40 pocket-lining residues estimated that nearly 65% of the residues are buried and 31% are deeply buried (data not shown), supporting the variable depth geometry (Figure S2A,B). The ellipsoid axis ratios of the inhibitor complexes, b/a (width-to-length, ~0.14 to 0.25) and c/a (depth-to-length, ~0.04 to 0.10), indicate a highly elongated and shallow pocket architecture (Figure S2A,B). Notably, the axis ratios of the carbohydrate-bound complex are higher than those of the inhibitor complexes, indicating a conformational variation in the YKL-40 pocket from an elongated cleft in the inhibitor complexes to a relatively wider and deeper geometry in the carbohydrate complex (Figure S2A,B). These findings suggest that YKL-40 structures represent distinct ligand-binding site geometries and that a single structure may not act as a general template for atazanavir recognition.

#### **Supplementary Note 2. Diversity of YKL-40-inhibitor interaction patterns**

Given the chemical diversity of YKL-40 PDB inhibitors and the plasticity of the YKL-40 ligand-binding site, we next sought to determine whether these ligands share conserved interaction patterns across the binding cleft that could inform the analysis of atazanavir interactions with critical amino acid residues. Analysis of structural interaction fingerprints (SIFTs) of the YKL-40-ligand complexes showed a major contribution to pocket hydrophobicity from aromatic residues (W99, W352, Y27, F261, F58), alongside other key residues (M204, E290) (Figure S3C). The most persistent W352 π-stack acts as the directional determinant for the deep binding of YKL-40 ligand (an average distance of 8 Å from bulk solvent, computed from PDB inhibitor complexes) (Figure S3C). The salt-bridge and H-bond interactions between D207 and the co-crystal inhibitors are present only in a subset of complexes (8R4X, 8R41, and 8R42) (Figure S3C), reflecting the interaction of negatively charged carboxylate side chain of D207 with protonated amine groups of the inhibitors (not shown).

These interactions correspond to positive-ionizable (PI) and HBD features on the ligand side, complementary to the negatively charged D207 residue (Figure S3C). This structural feature is unique to the heteroaryl-substituted piperidine class of YKL-40 inhibitors. Hence, the SIFT patterns indicate that hydrophobic along with directional contacts (π-stack) are the primary drivers of YKL-40 ligand binding (Figure S3C). We then performed a quadrant analysis to relate chemical scaffolds with interaction patterns (Figure S3A). This allowed us to identify chemically diverse ligands that develop a similar set of amino acid interactions within the YKL-40 ligand-binding site. Most of the YKL-40-ligand complexes occupied the bottom-left quadrant, indicating that most PDB ligands develop a variable set of amino acid interactions (Figure S3A). Exceptionally, the 8R4X, 8R41 and 8R42 complexes showed relatively high pairwise SIFT similarities (0.56-0.68) and were located in the top-left quadrant representing different chemistry and similar binding interactions (Figure S3A). The insights related to the data points of best-scoring dock pose of atazanavir with 10KA is discussed in the main text. Further, the reference structure showed lower SIFT similarity to all 6 inhibitor complexes (0.12-0.26), distinguishing the carbohydrate’s interaction fingerprint from those of the small-molecule inhibitors (Figure S3A). The disparity between low chemical similarity and the partially conserved SIFT interaction patterns points to a generalized ligand-binding hypothesis that YKL-40 relies on spatially conserved interaction hotspots, such as its network of aromatic residues, rather than a fixed set of chemical scaffolds. Collectively, these findings suggest that YKL-40-ligand complexes exhibit diversity in both chemical structure and protein interaction patterns while retaining similarity among a subset of inhibitor complexes.

#### **Supplementary Note 3. Feature assignments of the 10KA and 10JV receptor-derived pharmacophore models**

The receptor-derived 10KA pharmacophore hypothesis comprised 8 distinct features, including 3 HBAs, 1 HBD, 2 AROMs, and 2 HYD features (Figure S4A,D,Figure S5A). Feature-residue proximity analysis showed that the amino acid residues T293, Y206, and R263 contributed to the generation of HBA1, HBA2, and HBA3 features, respectively (Figure S4A). The feature labels (e.g., HYD1) describe the ligand-compatible pharmacophore properties inferred from the pocket environment, rather than the general biochemical classifications of the contributing amino acid residues. Of note, feature numbering is assigned independently within each individual model and therefore, features bearing the same label across different models do not necessarily indicate equivalent spatial or chemical features. Further, E290 conferred HBD1, whereas W352 and W99 anchored AROM1 and AROM2, respectively (Figure S4A). L356 and M204 contributed to the HYD1 and HYD2 features, respectively. Of note, the AROM1 and HYD2 features were spatially overlapping and were juxtaposed between the W352 and M204 residue locations (Figure S4A). The 10JV model contained an 8-feature hypothesis that consisted of 3 HBAs, 2 HBDs, 2 AROMs, and 1 HYD feature (Figure S4B,E, Figure S5B). Proximity mapping showed that T293, Y206, and D207 residues contributed to HBA1, HBA2, and HBA3 features respectively, while T293 and W99 were associated with HBD1 and HBD2 (Figure S4B). In addition, AROM1 and AROM2 were mapped back to W352 and Y206. Similar to 10KA model, the 10JV model retained the spatially overlapping AROM1 and HYD1. Further, T293 generated overlapping features of HBA1 and HBD1 (Figure S4B).

#### **Supplementary Note 4. Optimization of the receptor-derived pharmacophore models**

We first evaluated the ability of the receptor-derived pharmacophore models (Figure S4A-C,S3) to distinguish known YKL-40 inhibitors spanning different chemical classes from decoy molecules. To validate our models, we searched public databases (PubChem and ChEMBL) for known YKL-40 small-molecule inhibitors to use as the active set. However, we found only a limited series of YKL-40 inhibitors belonging almost exclusively to the 1-(heteroaryl)piperidin-4-amine (4-aminopiperidine) chemical class, rendering this collection unsuitable for validating a generalized model. Owing to the limited availability of structurally diverse YKL-40 inhibitors from public databases, we chose the 6 co-crystal inhibitors from the YKL-40 PDB complexes and used them as our initial active set. Because these 6 PDB inhibitors represent the broadest available chemical classes, they serve as a suitable benchmark to generate a generalized model. Further, we generated property-matched decoys using these 6 PDB inhibitors to validate the pharmacophore models.

Following the preparation of the YKL-40 active and decoy sets, we pursued the optimization of the pharmacophore models to identify features that can effectively discriminate known YKL-40 inhibitors from decoys. For this, we first verified whether the pharmacophore features derived from the protein coordinates of the two PDB complexes (10KA and 10JV) were internally consistent among the 6 PDB complexes. The consensus HBA3 feature (Figure S4C) did not match with the local chemistry of the 8R41 and 8R42 co-crystal inhibitors, which featured a salt bridge between D207 and the inhibitors’ amine group (not shown), an observation captured by the SIFT persistent interaction analysis (Figure S3C). Our earlier pharmacophore models based on YKL-40-ligand interactions represented this local region with PI and HBD features on the ligand side along with other lipophilic features, which resulted in the identification of molecular hits containing a central amine or piperazine ring towards the PI region with micromolar potency. Though the 8R4X co-crystal inhibitor belongs to the same 1-(heteroaryl)piperidin-4-amine (4-aminopiperidine) class as that of the 8R41 and 8R42 inhibitors, the oxygen atom in its morpholine ring qualified for the HBA3 match (not shown) and was included in the modeling. As a result, the 8R41 and 8R42 inhibitors were removed from the active set due to their feature inconsistency across complexes. We subsequently generated 67 conformers from the remaining 4 actives and 14,049 conformers from the 918 decoys, yielding an evaluation set of 14,116 conformers. The active-to-decoy ratio is 1:229.5, computed for unique molecules.

#### **Supplementary Note 5. Shape-constrained recognition of YKL-40 inhibitors and external validation**

We evaluated whether incorporating the ligand shape of the 10KA co-crystal inhibitor and the shape of the YKL-40 binding site in the 4-feature consensus model could further improve screening performance and ligand recognition. Specifically, we systematically varied shape tolerances in 0.5 Å increments across ranges of 0-1.5 Å for the ligand and 0-5.0 Å for the receptor. The consensus model with receptor and ligand tolerances of 2.5 Å and 0.5 Å achieved an ROC-AUC of 0.950 with 100% actives recovery (all 4 actives in the hit list) (Figure S6D). The enrichment factor at the top 5% of the sorted hit list based on pharmacophore fit RMSD (EF_5%_) for this model captured 2 actives, resulting in an EF_5%_ of 9.81 (Figure S6D). A comparison of alternative receptor and ligand tolerance combinations {1.5,0}, {1.5,0.5}, and {2.0,0.5} showed an EF_5%_ of 14.71, equating to the scoring of 3 actives in its top 5% of the sorted hit list (Figure S6D). However, our objective was to identify a model with high screening performance and 100% active recovery that could subsequently be extended to atazanavir pharmacophore fitting with appropriate shape constraints, rather than to deploy the model for identifying new YKL-40 small-molecule binders from chemical databases. Therefore, ROC-AUC was prioritized over EF_5%_ during model selection (Figure S6D). Further, we applied this consensus model with shape constraints to align atazanavir conformers, which were energy-minimized to enable a better feature fit and remove steric clashes (Figure S6B,C). The overall arrangement of functional groups was similar between the aligned poses obtained with and without shape constraints (Figure S6A-C). Energy minimization of the shape-constrained pose displaced it by 3.45 Å, reported as the minimized-pose RMSD (mRMSD) (Figure S6B,C).

We further evaluated the generalizability of the 4-feature consensus model with shape constraints by aligning it against an external validation set comprising known YKL-40 inhibitors (CHI3L1-IN-1, G28, K284, and G721-0282) (Figure S7,S6). CHI3L1-IN-1 and G28 aligned with the model securing a feature fit RMSD of 0.784 Å and 0.330 Å and an energy-minimized RMSD of 2.13 Å and 4.09 Å (Figure S7A,B). Although CHI3L1-IN-1 is the co-crystal inhibitor of 8R4X, its alignment with an RMSD <1 Å supported the feature consistency of the consensus model (Figure S7A).

This alignment serves as an internal consistency check rather than an independent external validation. The other two known YKL-40 inhibitors, K284 and G721-0282 did not align against the model. After relaxing the AROM1 feature, the consensus model with the remaining 3 HBA features (HBA1-3) and shape constraints successfully aligned all the 4 inhibitors after energy minimization (Figure S8A-D). These findings exemplify that the spatial arrangement of H-bond centers together with shape constraints captures shared structural characteristics of YKL-40 inhibitors spanning broad chemical classes. This includes molecules from the 1-(heteroaryl)piperidin-4-amine (4-aminopiperidine) (8R4X, CHI3L1-IN-1, 8R41, 8R42), oligopyridine (G28), thio-substituted quinazoline (10JZ, K284) and pyridopyrimidine (G721-0282) classes.

#### **Supplementary Note 6. Functional significance of the YKL-40 ligand-binding residues in relation to atazanavir binding**

We studied whether the critical interactions and features of atazanavir involve amino acid residues with known functional significance in YKL-40 ligand binding. The point mutations at W99 and W352 impaired chitin binding to YKL-40 (Figure S11). As described in the main text, atazanavir interacts with these residues through π-stacking, hydrophobic contacts and H-bonding (Figure S9E, 2D). Further, the π-stacking potential of W352 was captured as an AROM feature in our consensus model (Figure S4), and its inclusion in the model achieved the best screening performance (Figure S6D). Similarly, the crystal structure of the YKL-40-carbohydrate complex revealed critical contacts involved in stabilizing the bound chitin oligosaccharide, including π-stacking and H-bonding interactions with amino acid side chains. Atazanavir developed mostly similar interaction types at these carbohydrate-interacting amino acid residues, adopting a peptidomimetic conformation similar to a linear oligosaccharide (Figure S10).

Moreover, comparison of the HBA3 feature and the R263-mediated H-bonding interaction with the carbohydrate at the −1 subsite highlights a potentially important binding determinant (not shown), as atazanavir also formed persistent H-bonding interactions with R263 during simulations (Figure 2C,D). The role of the other binding-site residues is not known yet. Overall, these combined analyses provide a structural and computational framework for understanding the potential molecular basis of atazanavir-mediated YKL-40 inhibition.

### **Supplementary Tables**

**Table S1. Representative primary screen results.** Normalized fluorescence and z-score relative to the compound-population mean, with catalogue number, CAS, molecular weight and clinical development status. Ranked by z-score; first 10 rows shown here.

| Catalogue no. | Compound | CAS | MW | Clinical status | Fnorm | z-score |
| --- | --- | --- | --- | --- | --- | --- |
| HY-17367 | Atazanavir | 198904-31-3 | 704.86 | Launched | 0.8167 | 3.79 |
| HY-N2909 | Aurantiamide | 58115-31-4 | 402.49 | No Development Reported | 0.8014 | 2.68 |
| HY-122524 | 7-Methylguanosine | 20244-86-4 | 297.27 | No Development Reported | 0.795 | 2.21 |
| HY-Y0265 | Isatin | 91-56-5 | 147.13 | No Development Reported | 0.7921 | 2 |
| HY-W011151 | trans-Zeatinriboside | 6025-53-2 | 351.36 | No Development Reported | 0.7823 | 1.29 |
| HY-N2309 | Kainic acid | 487-79-6 | 213.233 | No Development Reported | 0.7819 | 1.27 |
| HY-N0915 | Melittoside | 19467-03-9 | 524.47 | No Development Reported | 0.7816 | 1.24 |
| HY-W018601 | Nortropine | 538-09-0 | 127.19 | No Development Reported | 0.7812 | 1.21 |
| HY-W342604 | N-Acetylputrescine | 5699-41-2 | 130.19 | Phase 2 | 0.7812 | 1.21 |
| HY-N1637 | 1-Methyl-2-pentyl-4(1H)-quinolinone | 22048-98-2 | 229.32 | No Development Reported | 0.7809 | 1.19 |

**Table S2. Biophysical and cellular potency by model.** Fitted parameters with 95% confidence intervals where estimable.

| Model | Assay | Parameter | Value | CI | Plateau |
| --- | --- | --- | --- | --- | --- |
| GBM-PD01 | HTRF YKL-40–ITGB5 | IC50 (µM) | 0.70 | 0.40-1.74 | 32% of vehicle |
| GBM-PD01 | HTRF YKL-40–SDC1 | IC50 (µM) | 0.66 | 0.42-1.21 | 30% of vehicle |
| GBM-PD02 | HTRF YKL-40–ITGB5 | IC50 (µM) | 1.50 | 0.71-3.03 | 15% of vehicle |
| GBM-PD02 | HTRF YKL-40–SDC1 | IC50 (µM) | 0.63 | 0.51-0.96 | 23% of vehicle |
| GBM-PD03 | HTRF YKL-40–ITGB5 | IC50 (µM) | 0.79 | 0.40-2.06 | 39% of vehicle |
| GBM-PD03 | HTRF YKL-40–SDC1 | IC50 (µM) | 0.67 | 0.36-1.11 | 33% of vehicle |
| GBM-PD04 | HTRF YKL-40–ITGB5 | IC50 (µM) | 1.20 | 0.80-2.38 | 38% of vehicle |
| GBM-PD04 | HTRF YKL-40–SDC1 | IC50 (µM) | 0.56 | 0.33-1.40 | 32% of vehicle |
| GBM-PD05 | HTRF YKL-40–ITGB5 | IC50 (µM) | 0.79 | 0.49-1.36 | 32% of vehicle |
| GBM-PD05 | HTRF YKL-40–SDC1 | IC50 (µM) | 1.24 | 0.71-2.27 | 27% of vehicle |
| GL261-CHI3L1 | HTRF YKL-40–ITGB5 | IC50 (µM) | 0.95 | 0.67-1.49 | 34% of vehicle |
| GL261-CHI3L1 | HTRF YKL-40–SDC1 | IC50 (µM) | 0.37 | 0.27-0.63 | 34% of vehicle |
| U87MG-CHI3L1 | HTRF YKL-40–ITGB5 | IC50 (µM) | 0.81 | 0.52-1.12 | 37% of vehicle |
| U87MG-CHI3L1 | HTRF YKL-40–SDC1 | IC50 (µM) | 1.05 | 0.65-1.90 | 25% of vehicle |
| GBM-PD02 | CETSA atazanavir (3 µM) | Tm (°C) | 55.47 | SD 0.49 | n=4 |
| GBM-PD02 | CETSA inactive analogue (3 µM) | Tm (°C) | 52.73 | SD 0.48 | n=4 |
| GBM-PD02 | CETSA vehicle | Tm (°C) | 52.34 | SD 0.30 | n=4 |
| GL261-CHI3L1 | CETSA atazanavir (3 µM) | Tm (°C) | 56.03 | SD 0.67 | n=4 |
| GL261-CHI3L1 | CETSA inactive analogue (3 µM) | Tm (°C) | 52.56 | SD 0.41 | n=4 |
| GL261-CHI3L1 | CETSA vehicle | Tm (°C) | 52.01 | SD 1.26 | n=4 |
| U87MG-CHI3L1 | CETSA atazanavir (3 µM) | Tm (°C) | 56.56 | SD 1.03 | n=4 |
| U87MG-CHI3L1 | CETSA inactive analogue (3 µM) | Tm (°C) | 52.96 | SD 0.79 | n=4 |
| U87MG-CHI3L1 | CETSA vehicle | Tm (°C) | 52.52 | SD 0.68 | n=4 |
| GBM-PD02 | CETSA 55 °C dose-response | EC50 (µM) | 0.625 | - | - |
| GL261-CHI3L1 | CETSA 55 °C dose-response | EC50 (µM) | 0.595 | - | - |
| U87MG-CHI3L1 | CETSA 55 °C dose-response | EC50 (µM) | 0.631 | - | - |
| GBM-PD01 | Migration | IC50 (µM) | 1.09 | - | - |
| GBM-PD01 | Viability | IC50 (µM) | >30 | - | - |
| GBM-PD02 | Migration | IC50 (µM) | 1.48 | - | - |
| GBM-PD02 | Viability | IC50 (µM) | 4.0 | - | - |
| GBM-PD03 | Migration | IC50 (µM) | 1.85 | - | - |
| GBM-PD03 | Viability | IC50 (µM) | 6.22 | - | - |
| GBM-PD04 | Migration | IC50 (µM) | 1.34 | - | - |
| GBM-PD04 | Viability | IC50 (µM) | 6.11 | - | - |
| GBM-PD05 | Migration | IC50 (µM) | 1.95 | - | - |
| GBM-PD05 | Viability | IC50 (µM) | 4.45 | - | - |
| GL261-CHI3L1 | Migration | IC50 (µM) | 1.62 | - | - |
| GL261-CHI3L1 | Viability | IC50 (µM) | 4.75 | - | - |
| Normal human astrocytes | Migration | IC50 (µM) | 1.2 | - | - |
| Normal human astrocytes | Viability | IC50 (µM) | >30 | - | - |

**Table S3. Pharmacokinetic parameters.** Values are mean ± s.d. unless stated.

| Parameter | Unit | Value | Note |
| --- | --- | --- | --- |
| MDCK-MDR1 Papp A→B | 1e-6 cm/s | 7.02 ± 0.92 | n=4 |
| MDCK-MDR1 Papp B→A | 1e-6 cm/s | 20.68 ± 3.46 | n=4 |
| Efflux ratio | - | 2.95 | P-gp substrate |
| fu, plasma | fraction | 0.114 ± 0.019 | n=4 |
| fu, brain | fraction | 0.079 ± 0.012 | n=4 |
| Plasma Cmax (20 mg kg^-1^ PO) | ng/mL | 4988 | at 1 h |
| Tumor Cmax | ng/g | 2095 | at 2 h |
| AUC0-24 plasma | ng·h/mL | 31852 | — |
| AUC0-24 normal brain | ng·h/g | 6739 | — |
| AUC0-24 tumor | ng·h/g | 11236 | — |
| Kp normal brain | - | 0.212 | — |
| Kp tumor | - | 0.353 | — |
| Kp,uu normal brain | - | 0.147 | — |
| Kp,uu tumor | - | 0.245 | — |
| Estimated unbound tumor Cmax | µM | 0.236 | vs EC50 0.61 µM |

**Table S4. Orthotopic GL261 survival statistics.** Cox models are stratified by randomization block. Atazanavir 40 mg kg^-1^ versus inactive analogue 40 mg kg^-1^: log-rank P = 5.2 × 10^-5^. One 40 mg kg^-1^ mouse was censored at day 60.

| **Group** | **n** | **Median (d)** | **ILS** | **Log-rank *P*** | **Cox HR (95% CI)** | **Cox *P*** |
| --- | --- | --- | --- | --- | --- | --- |
| vehicle | 15 | 27 | – | reference | – | – |
| Atazanavir 10 mg kg^−1^ | 15 | 24 | −11% | 0.364 | 1.75 (0.77-4.00) | 0.183 |
| Atazanavir 20 mg kg^-1^ | 15 | 37 | +37% | 0.038 | 0.42 (0.19-0.91) | 0.028 |
| Atazanavir 40 mg kg^-1^ | 15 | 43 | +59% | 1.8 × 10^-4^ | 0.21 (0.09-0.52) | 7.0 × 10^-4^ |
| Inactive analogue 40 mg kg^-1^ | 15 | 28 | +4% | 0.650 | 1.01 (0.45-2.25) | 0.989 |

**Table S5. Terminal pharmacodynamic, immune and cytokine readouts**. Mean ± s.d. per group (n = 8 animals); P values are Welch's t-test against vehicle. Dose trend is Spearman correlation of readout against assigned dose across all individual animals (n = 32), not across group means. P values are nominal and unadjusted for multiple comparisons across readouts.

| Readout | Vehicle | 10 mg kg^-1^ | 20 mg kg^-1^ | 40 mg kg^-1^ | Dose trend |
| --- | --- | --- | --- | --- | --- |
| Soluble YKL-40 (% vehicle) | 101.42 ± 10.83 | 121.62 ± 15.58 (P=0.010) | 123.83 ± 16.25 (P=0.007) | 135.36 ± 14.61 (P < 0.001) | rho=+0.64, P < 0.001 |
| YKL-40–SDC1 complex index (% vehicle) | 97.42 ± 3.84 | 83.70 ± 5.88 (P < 0.001) | 76.73 ± 9.38 (P < 0.001) | 70.28 ± 8.90 (P < 0.001) | rho=-0.80, P < 0.001 |
| pFAK / total FAK | 1.03 ± 0.17 | 0.79 ± 0.14 (P=0.010) | 0.77 ± 0.18 (P=0.012) | 0.70 ± 0.19 (P=0.003) | rho=-0.54, P=0.001 |
| pERK / total ERK | 0.93 ± 0.14 | 0.83 ± 0.18 (P=0.236) | 0.89 ± 0.14 (P=0.576) | 0.79 ± 0.20 (P=0.129) | rho=-0.26, P=0.148 |
| VEGF (pg/mg) | 408.33 ± 84.29 | 385.70 ± 107.78 (P=0.648) | 365.46 ± 50.12 (P=0.241) | 324.24 ± 53.05 (P=0.035) | rho=-0.35, P=0.047 |
| TAM (% CD45+CD11b+F4/80+) | 38.09 ± 4.47 | 34.81 ± 5.67 (P=0.220) | 34.81 ± 3.66 (P=0.131) | 30.94 ± 4.92 (P=0.009) | rho=-0.44, P=0.011 |
| CD206+ (% of TAM) | 62.24 ± 9.87 | 53.72 ± 5.14 (P=0.054) | 50.90 ± 5.05 (P=0.015) | 51.52 ± 2.95 (P=0.018) | rho=-0.45, P=0.011 |
| SPP1+ (% of TAM) | 47.05 ± 9.76 | 41.91 ± 7.33 (P=0.255) | 41.98 ± 7.09 (P=0.257) | 35.53 ± 7.50 (P=0.020) | rho=-0.44, P=0.012 |
| CD8+ (% of CD45+) | 12.31 ± 2.18 | 12.82 ± 2.75 (P=0.688) | 13.84 ± 3.90 (P=0.354) | 13.70 ± 2.69 (P=0.276) | rho=+0.24, P=0.187 |
| CXCL10 (pg/mg) | 68.5 ± 13.2 | 69.1 ± 7.5 (P=0.918) | 57.3 ± 6.2 (P=0.055) | 68.8 ± 9.6 (P=0.963) | rho=-0.09, P=0.633 |
| IL-10 (pg/mg) | 168.5 ± 26.1 | 146.0 ± 27.4 (P=0.115) | 145.5 ± 29.5 (P=0.121) | 136.2 ± 20.2 (P=0.016) | rho=-0.43, P=0.014 |
| IL-12p70 (pg/mg) | 31.5 ± 6.5 | 34.1 ± 4.5 (P=0.368) | 36.5 ± 4.4 (P=0.096) | 37.2 ± 6.3 (P=0.097) | rho=+0.45, P=0.009 |
| TGF-β (pg/mg) | 120.1 ± 16.4 | 114.1 ± 25.2 (P=0.585) | 114.4 ± 16.1 (P=0.499) | 104.3 ± 22.7 (P=0.137) | rho=-0.30, P=0.096 |
| TNF (pg/mg) | 98.2 ± 21.6 | 93.1 ± 18.9 (P=0.627) | 90.2 ± 16.3 (P=0.420) | 100.2 ± 17.0 (P=0.837) | rho=+0.02, P=0.908 |
